# Remodeling of mitochondrial function is a tissue-specific hallmark of aging

**DOI:** 10.64898/2026.12.22.776131

**Authors:** Nils Grotehans, Madison Jerome, Nicolai R. Hathiramani, Ines Uriquizo Velasco, Alexandra E. Jerrett, Manisha Kunala, Diana Fajardo Palomino, Claire E. Shamber, Thang Do, Jonathan Valeros, Paula Vo, Joe Harrahy, Yunguang Du, Ozkan Aydemir, R. Stefan Isaac, Jessica B. Spinelli

## Abstract

Mitochondrial dysfunction is often considered a hallmark of aging due to progressive decline in bioenergetic capacity driven by oxidative damage. Whether other mitochondrial functions are affected by aging, and if mitochondrial dysfunction persists equally across tissues, is not well understood. Here, we find that mitochondrial functions in bioenergetics, biosynthesis, and signaling are distinctly remodeled across murine tissues. Tissues from aged mice lack the hallmark metabolic signatures of bioenergetic and oxidative stress and paradoxically do not exhibit changes in mitochondrial central carbon pathways such as the tricarboxylic acid cycle. Instead, aged mice exhibit tissue-specific reprogramming of the mitochondrial electron transport chain (ETC), characterized by alterations in electron carrier composition and ETC-associated reduction and oxidation reactions with the most distinct pattern of remodeling observed in the perigonadal white adipose tissue (pgWAT). Together, this resource refines the current model of age-related mitochondrial dysfunction, revealing context-specific remodeling programs tuned to the physiological demands of tissues as they age.

## Introduction

The global population is rapidly aging, with projections indicating that by 2030 nearly 18% of people worldwide will be 60 or older^1^. As people are living longer, there is a rise in age-associated ailments like cardiovascular disease, obesity, neurocognitive decline, diabetes, and cancer^2–7^. Aging hallmarks span all facets of cell biology, including genomic instability, epigenetic alterations, loss of proteostasis, suppressed macroautophagy and nutrient sensing, senescence, stem cell exhaustion, chronic inflammation, and mitochondrial dysfunction ^8 9,10^.

The idea of mitochondrial dysfunction emerged from Denham Harman’s free radical theory of aging^11^, in which reactivity of iron and oxygen trigger radical species that accelerate aging by damaging nucleobases of DNA, introducing mutations. Later studies explicitly nominated mitochondrial oxygen utilization as the source of these reactive oxygen species (ROS)^12^. Indeed, mitochondria produce the majority of ROS in mammalian cells from electron flow through the electron transport chain (ETC), ^13,14 15 16 17 18^ a series of reduction and oxidation (redox) reactions that enable mitochondrial functions in bioenergetics, biosynthesis, and signaling^19^.

The combination of local ROS production and replication errors introduced by mitochondrial DNA (mtDNA) polymerase gamma cause a progressive buildup of mtDNA mutations throughout aging ^20 21 22 23,24^. Notably, these mechanisms are not equally weighted, since the predominance of transitions among age-associated mtDNA mutations points to replication errors and spontaneous deamination, rather than oxidative damage, as the primary driver^25^. Extensive research has shown that provoking high levels of mtDNA damage, such as in mice with deficient mtDNA polymerase,^26 27^ is sufficient to propagate and potentiate mitochondrial dysfunction, leading to shortened lifespan, hindered mitochondrial metabolism, and age-associated illnesses ^27 28 29 30 31,32^. However, it remains unclear whether the extent of mtDNA damage accrued during aging is enough to alter mitochondrial function. This is especially important given mtDNA heteroplasmy, in which a single cell possesses hundreds of copies of mtDNA, some of which are mutant and others wild type^33^. While aging certainly is associated with mtDNA damage, a causal link between the extent of mtDNA damage and changes in mitochondrial function has not been established.

Moreover, the specific functions of mitochondria that are altered with aging remains vastly understudied. There is robust evidence for dysregulation of mitochondrial proteostasis in aging, leading to instability of ETC complexes and super complexes ^34,35^. Furthermore, when cells enter senescence, mtDNA leaks out of mitochondria, triggering an inflammation cascade through cGAS-STING signaling, TLR-9, and inflammasome activation ^36,37^. Changes in mitochondrial dynamics and suppression of mitophagy (selective degradation of damaged mitochondria) have also been implicated in aging ^38 39 40 41 42 43^ . However, little is understood to-date about how aging impacts the metabolic functions of mitochondria^44,45 46^.

Most research to-date has focused on mitochondrial bioenergetics, in which reduced rate of mitochondrial ATP synthesis, likely due to reduced cytochrome c oxidase activity, has been reported in aged muscle, brain, and heart from humans, monkeys, and rats, respectively ^47 48–53^. Changes in mitochondrial ETC subunit expression and reduced assembly of supercomplexes contribute to these aging-induced defects in mitochondrial bioenergetics ^34 54,55^. However, little is understood about the extent in which other mitochondrial functions, such as in biosynthesis, redox homeostasis, and signaling, change during aging. Given the recent discoveries of tissue-specific metabolic aging profiles in mice and humans ^56^, and tissue-specific metabolic flux with age^57^, we considered the possibility that mitochondrial function may similarly undergo tissue-specific remodeling, as opposed to becoming overtly dysfunctional, upon aging.

## Results

### Metabolic aging is highly tissue-specific without signs of mitochondrial dysfunction

To determine how mitochondrial function changes in aging tissues, we profiled metabolites using high-resolution liquid chromatography-mass spectrometry (LC-MS) in eight tissues (liver, pancreas, gastrocnemius muscle, spleen, heart, perigonadal white adipose tissue (pgWAT), brain, and kidney) from young (9-week) and old (85-week) male and female mice (Figure 1A). Of 481 metabolites in our targeted panel, 284 were detected in at least one tissue, averaging 199 metabolites analyzed per tissue, with 60% of the metabolites present in 6 or more tissues (Figure 1B-C).

Aging profoundly remodeled the metabolome across all examined tissues, with an average of one-third of the detected metabolites showing significant age-associated changes, ranging from 25% of metabolites changing in the spleen to 58% changing in the brain (Figure 1B). Given these widespread metabolic shifts, we asked whether metabolic changes in a given tissue could separate age status of the mouse. Principal component analysis (PCA) of whole-tissue metabolomes revealed variable degrees of age-dependent separation across tissues, with the most pronounced separation along the first two principal components observed in the liver and kidney (Figure 1D) which was further strengthened upon sex-segregation (Figure S1A). Despite substantial overlap between young and aged samples in several tissues, permutational multivariate analysis of variance (PERMANOVA) revealed significant age-associated metabolic differences in all eight tissues. Age accounted for 8–18% of total metabolic variation, with the strongest association observed in the brain and the weakest in the heart, in line with the highest and lowest number of significantly changed metabolites observed in these tissues (Figure 1B). Furthermore, we found that the pgWAT of aged mice became significantly more metabolically homogeneous (dispersion -31%, adj. p-value=0.0024), whereas the pancreas was the only tissue that became significantly more heterogenous with age (dispersion 26%, adj. p-value 0.036). Collectively, these data reveal that no tissue was resistant to metabolic aging, however, magnitude, directionality- and sex-dependency of the observed metabolic changes varied strongly between tissues, suggestive of tissue-specific aging trajectories.

While our data reveal that tissues have metabolic signatures that can separate age-status, it is unclear if the same metabolic signatures drive these predictions across tissues. To assess how similar age-related metabolic changes are across tissues, we correlated the log2 fold changes of the 93 metabolites that changed significantly with age in at least one tissue (Figure 1E). Overall, metabolic changes in aged tissues weakly correlated with one another (0–0.5). The spleen and heart (0.60) showed the strongest positive correlations raising the need to investigate this phenomenon further in future studies given the proliferative nature of cells within the spleen but not in the heart (Figure 1E). Strikingly, the pgWAT frequently displayed negative Pearson correlations with other tissues, indicating the opposite trends in metabolic changes with aging (Figure 1E). This was most prominent when comparing pgWAT to the kidney (–0.29) and spleen (–0.25) (Figure 1E). Interestingly, the heart and gastrocnemius muscle are also negatively correlated with one another (-0.24), demonstrating that different muscle types undergo distinct metabolic trajectories with age (Figure 1E).

To determine which metabolites were the drivers of these tissue correlations, we next visualized the fold change of the metabolites significantly altered in at least one tissue in a heatmap and performed hierarchical clustering (Figure 1F). Most metabolites exhibited moderate changes (|log₂ fold change| < 2), except for oxidized and reduced glutathione, which were markedly decreased in the aged pancreas and kidney tissues and increased in the aged pgWAT (Figure 1F). Similarly, for many other metabolites, pgWAT had the most distinct trends with age. For example, we detected an accumulation of multiple carnitine species, including 3-dehydroxycarnitine, CAR 12:0, and CAR 2:0, alongside a reduction in intermediates of phospholipid synthesis such as CDP-choline, phosphatidylcholine (PC), and phosphatidylethanolamine (PE) (Figure 1F). Other tissues either did not alter or modestly increased these metabolites. These changes indicate an opposing regulation of β-oxidation and phospholipid metabolism in aging pgWAT compared to other tissues that warrants further investigation.

In contrast to certain metabolites that very uniquely change in the pgWAT with age, a subset of metabolites, particularly nucleobases and nucleosides, were identified by Metaboanalyst pathway analysis as universally altered across tissues, albeit sometimes in opposing directions (Figure 1F, S1B). Specifically, purine precursors including inosine, adenine, guanosine, guanine, and hypoxanthine were elevated in the aged heart, spleen, and pancreas, while the corresponding nucleoside triphosphates were reduced, suggesting these tissues might increase purine salvage activity to compensate for depleted nucleotide pools. (Figure 1E-F). Metabolic changes upon aging in these three tissues also had positive Pearson correlations with each other(Figure 1E), meaning that changes in purine metabolism are prominent drivers of the tissue correlations with aging. Notably, the opposite trend for nucleotide metabolism was true of the aged pgWAT, muscle, and liver, with elevated nucleoside triphosphates and unchanged or even reduced levels of purine precursors (Figure 1F). This pattern suggests that changes in nucleotide metabolism may underlie correlations between tissues in their aging trajectories, with the direction of these changes tissue specific.

To determine if other metabolite classes are universally changed across aging tissues, metabolites were grouped into classes; all metabolites, nucleotides, amino acids, carbohydrates, and TCA-cycle intermediates (Figure 1G-K). Notably no single grouping displayed a uniform change with age across tissues (Figure 1G-K). Amino acid profiles were regulated in a highly tissue-specific manner, with pronounced age-associated depletion observed in brain and skeletal muscle, potentially reflecting neuronal decline and muscle wasting (Figure 1I). Interestingly, compared to the other metabolite subclasses analyzed, the TCA cycle metabolites were relatively stable with aging, suggestive of minimal aging-induced dysfunction in this central mitochondrial pathway (Figure 1K).

Given the lack of global changes at the metabolite-class level, we next asked whether individual metabolites, especially mitochondrial ones, could serve as common aging hallmarks. Most metabolites (59%) were altered in only one or two tissues, and only 10% were commonly altered among five or more aging tissues (Figure 1L). Histamine, 3-hydroxybutyric acid (3-HB), and hypotaurine, emerged as the most universally age-regulated metabolites (Figure 1M-O), in agreement with prior findings ^57 56^ . Histamine, which is an immunomodulatory metabolite secreted by mast cells that promotes immune cell recruitment and pro-inflammatory cytokine production^58^, was the only metabolite universally upregulated across aged tissues, except in the brain, where it was undetected (Figure 1M). In contrast, 3-HB, an anti-inflammatory metabolite^59^, was depleted in all tissues except brain and spleen, where it was not detected (Figure 1N). Histamine accumulation and 3-HB depletion are consistent with the well-established systemic low-grade inflammation during aging, commonly referred to as inflammaging^60^. 3-HB is also a bioenergetic reservoir, produced by liver mitochondria from β-oxidation-derived acetyl-CoA during fasting, and serves as an alternative fuel to glucose^61^. Supplementation extends lifespan in *C. elegans* and improves muscle and cognitive function in mice and humans^62 63–65^. Thus, 3-HB decline may indicate altered mitochondrial fuel preference or impaired adaptive fuel remodeling at the systems-level with age.

Hypotaurine was downregulated with age in six out of seven tissues analyzed (Figure 1O). The reactive sulfinic acid group on hypotaurine directly scavenges the ROS hydrogen peroxide *in vitro*, forming taurine in the process^66,67^. Both hypotaurine and its derivative taurine have been implicated as antioxidants and anti-aging metabolites, respectively ^68,69^. Taurine supports mitochondrial translation via uridine modification of mitochondrial tRNAs, thereby ensuring proper ETC function^70^. Additionally, taurine supplementation has been reported to increase superoxide dismutase (SOD) levels, further supporting its role in ROS defense^71^. Although the extent of non-enzymatic taurine formation from hypotaurine remains unclear, the hypotaurine-taurine axis may act as a multilayered defense against age-accumulated ROS, buffering mtDNA damage and mitochondrial dysfunction. Consistent with this, hypotaurine was reduced in pancreas, muscle, spleen, heart, pgWAT, and kidney (Figure 1O), whereas taurine remained stable in muscle, spleen, heart, pgWAT, and brain and even increased in liver, pancreas, and kidney (Figure S1C), in line with recent findings^57^.

As the top universal aging-induced metabolic changes are not linked directly to mitochondrial dysfunction, we next took a deeper look at how aging impacts metabolites whose levels are indicative of mitochondrial function. ATP, NAD⁺, and GSH have frequently been reported to decline during aging due to the accumulation of mtDNA damage and ETC dysfunction ^72 73,74^. Surprisingly, most tissues displayed little to no change in ATP levels (Figure 1P), with minor reductions only observed in the male pancreas, heart, and kidney, and the female spleen, pgWAT, and brain (Figure S1E). Interestingly, all other tissues analyzed were not significantly altered, and the female liver even displayed a significant elevation of ATP in aged mice (Figure S1E). Thus, ATP levels are not a universal indicator of age status across tissues, and likely suggest tissue-specific, as opposed to universal, alterations in mitochondrial function upon aging.

NAD⁺, a prominent mitochondrial cofactor that facilitates oxidation reactions, has been reported to decline with age across species and is a major target of anti-aging interventions^75^. In our analysis, NAD⁺ levels declined only in the spleen and the female kidney, and were significantly increased in aged female liver, aged male and female pgWAT, and female brain (Figure S1F; 1Q). These findings align with recent multi-organ metabolomics studies reporting no global decline of NAD⁺ in mouse tissues ^56 76^ .

As the dogma implies mtDNA damage accumulates in aging in a manner that potentiates mitochondrial ROS production, we next examined metabolic signatures of oxidative stress. Glutathione (GSH), an antioxidant that quenches ROS as it toggles between its oxidized (GSSG) and reduced state, exhibited tissue-specific regulation rather than a global age-dependent decline. GSH was significantly reduced in the pancreas, kidney, and brain (Figure 1R), but was notably increased in the pgWAT (Figure 1R). However, except for the pancreas, these changes in GSH levels across tissues coincided with a lack of reduction in the ratio of reduced vs oxidized glutathione (GSH/GSSG) (Figure S1D), suggestive of minimal oxidative stress across tissues upon aging. Whether the degree of oxidative stress upon aging is enough to trigger mitochondrial dysfunction, or if upregulation of antioxidant defense mechanisms other than the GSH:GSSG redox pair overcome the aging-induced elevations in ROS, remains unclear.

### Remodeling of mitochondrial metabolism, instead of mitochondrial dysfunction, underlies tissue aging trajectories

Our data reveal profound, tissue-specific metabolic remodeling with aging that predicts tissue age status. Only a few metabolites change commonly across tissues, and none implicate overt mitochondrial dysfunction. Given this, we specifically examined how aging impacts metabolism within the mitochondrial compartment. To this end, mitochondria were isolated by differential centrifugation from the five tissues that had enough remaining material after analysis of the whole tissue metabolome (Figure 1). Mitochondrial fractions were largely devoid of cytosolic markers such as Vinculin and enriched for mitochondrial markers like ETC-complex subunits and TOM20 (Figure 2A). Catalase was detectable in mitochondrial fractions, suggesting either physiologically relevant peroxisome-mitochondrial tethering or peroxisomal contamination of the crude mitochondrial isolates (Figure 2A). Polar metabolomics detected 150 metabolites, 140 of which were present in mitochondria of all tissues (Figure 2B). Although purified mitochondria from different tissues shared most of the same metabolites, PCA clearly separated the mitochondrial metabolomes by tissue, independently of their age status, suggesting tissue-specific baseline metabolic programs within the mitochondrial compartment that are tailored to the physiological demands of each tissue (Figure 2C). The baseline mitochondrial metabolome of murine kidney and brain exhibited the strongest segregation, whereas mitochondria from pancreas and heart were most similar (Figure 2C). Among the strongest drivers of this tissue-specificity in the kidney mitochondrial metabolome was guanidoacetic acid (GAA), (Figure 2D), a precursor for creatine synthesized from arginine and glycine by the mitochondrial enzyme AGAT^77 78^, was more than 9-fold higher in mitochondria from kidney compared to other tissues.

While our PCA analysis confirmed baseline metabolic differences between mitochondria of different tissues, surprisingly our data also revealed that for most tissues (pancreas, brain, kidney, and liver), age-induced changes to the mitochondrial metabolome were minimal (Figure 2E). Notably none of the observed changes in the purified mitochondria were indicative of mitochondrial dysfunction. For example, metabolites of the TCA cycle (Figure 2F) were remarkably resistant to age-induced changes, consistent with our whole tissue metabolome analyses (Figure 1K, Figure 2G-K). Only α-Ketoglutarate in the kidney and malate in the heart showed a significant age-induced increase (Figure 2I, K). Similarly, ATP and NAD+ were largely unchanged, with NAD+ only accumulating in mitochondria from the aged heart (Figure 2M).

Of note, tissue material constraints meant this study did not capture the full mitochondrial metabolome, and this analysis covered only a subset of the tissues used for the whole-tissue analyses in Figure 1. Therefore, to deepen our analysis of the mitochondrial metabolome across tissues with age, we curated a list of all mitochondrial metabolites in our targeted dataset using the Human Metabolome Database ^79^, a high-confidence mitobolome database ^80^, and additional manual curation (Figure 2O, P). We then re-analyzed the whole tissue metabolomics dataset with this filtered list. The average abundance of all mitochondrial metabolites was largely unchanged with age across tissues except for the muscle, pgWAT, and brain, which exhibited a moderate reduction in global mitochondrial metabolite levels (Figure S2A). Most mitochondrial metabolites were significantly regulated in only one or two tissues, and only a small subset exhibited age-dependent regulation across multiple tissues (Figure 2Q), suggestive of tissue-specific changes in mitochondrial function with age.

To determine whether mitochondria-associated metabolites recapitulate the tissue-specific patterns of metabolic aging observed in our whole-tissue analysis (Figure 1), we performed PCA on our curated mitochondrial metabolite dataset (Figure 2S). Similar to our analysis of the complete metabolome, PERMANOVA analysis of this mitochondrial subset revealed significant age-associated metabolic differences in all eight tissues, with age accounting for 7.5–18.4% of the total variation. Remarkably, despite a substantially lower number of metabolites in this analysis, the proportion of variation associated with age remained largely comparable across tissues, with the brain and heart exhibiting the strongest and weakest age associations, respectively. Sex-stratified PCA revealed more pronounced age-dependent separation in several tissues, particularly the kidney (Figure S2B). Furthermore, significant age-by-sex interactions were preserved in all five tissues identified in our whole-metabolome analysis, including the kidney, pgWAT, liver, pancreas, and spleen. The opposing changes in metabolic variability observed in aged pgWAT and pancreas were also maintained following mitochondrial metabolite filtering (pgWAT dispersion -29%; Pancreas dispersion +34%). Pearson correlation analyses on the mitochondrial metabolomes strengthened the positive and negative inter-tissue correlations with age observed in the whole tissue metabolome analysis, suggesting a prominent role for mitochondrial metabolites in driving aging trajectories (Figure 2R). Hierarchical clustering of the log2 fold changes of mitochondrial metabolites further corroborated the similarity in aging trajectories of mitochondrial metabolites across tissues (Figure 2T). Changes in mitochondrial metabolites in the aged pgWAT appear to diverge the most from other tissues, with prominent reductions in orotate and CDP-choline, and an increase in GSH, distinguishing it from the rest (Figure 2T). Thus, both direct mitochondrial metabolite analysis and filtering of whole-tissue data for mitochondrial signatures reveal distinct, tissue-specific patterns of metabolic remodeling with age that do not uniformly reflect mitochondrial dysfunction.

### Mitochondrial genome copy number and detectable heteroplasmic SNV burden are maintained during aging

With age, the mitochondrial genome is particularly susceptible to mutations due to its proximity to the ETC, a major source of ROS, and its limited DNA repair capacity ^81,82^. Elevating the mtDNA mutation rate has been shown to be sufficient to drive accelerated aging and exacerbate decline in tissue function ^27^. However, it remains unclear whether naturally occurring mtDNA mutation rates in tissues are sufficient to drive mitochondrial dysfunction. Thus far, our metabolomic data provide little evidence of overt mitochondrial dysfunction with age in any of the tissues examined (Figure 2). Therefore, we next asked to what extent tissues maintain mitochondrial genome integrity and associated mitochondrial functions during aging. First, mtDNA copy number was assessed across tissues by qPCR analysis of isolated total genomic DNA from 12 young and old mice (Figure 3A). These data reveal that aged tissues preserve mtDNA copy number remarkably well with no significant changes in mtDNA content in most tissues, an increase in mtDNA content in the aged muscle, and a decrease in mtDNA content in the aged kidney (Figure 3A). These observations also held true when separating analysis of mtDNA across tissues by sex (Figure S3A). Analysis of the protein abundance of ETC complex subunits using a publicly available quantitative proteomics dataset in young and aged mice^83^ revealed minor age-related changes (Figure 3B). Muscle was the only tissue with an increase of ETC-proteins (10%), while liver, heart, and kidney showed slight reductions (<5%) (Figure 3B). The pgWAT was the only tissue with a notable disconnect between mtDNA levels and ETC protein abundance, as mtDNA was stable, but ETC protein levels were significantly reduced with age (Figure 3A, B).

Although mtDNA copy number and ETC protein abundance were largely maintained during aging, these measurements do not establish whether mtDNA sequence integrity is similarly preserved. To directly assess mtDNA sequence variation, we performed deep sequencing of long-range PCR-amplified mtDNA from heart, kidney, liver, and skeletal muscle of young and aged mice (n = 12 per age group per tissue). Examination of candidates of the genome-wide distribution of detected single nucleotide variants (SNVs) revealed heteroplasmies at multiple positions across the mitochondrial genome (Figure 3C). Using two independent variant callers and stringent quality filters, we identified 15 distinct qualifying heteroplasmic SNVs (≥1% and <95% heteroplasmy), represented by 46 sample-level observations across the 96 tissue samples (Table S1). Qualifying variants required a passing call from at least one caller, sufficient high-quality sequencing depth, and alternate allele support from both read orientations. Additional filtering excluded variants near PCR primer-binding sites or complex variant calls, as well as those with discrepancies between caller-reported and independently calculated allele frequencies. We did not detect a statistically significant age-associated increase in heteroplasmic SNVs per tissue sample in any of the four tissues examined (Figure 3D; all adjusted p > 0.05). This conclusion remained unchanged when using less restrictive variant-filtering criteria.

The qualifying variants were predominately transitions (12/15, 80%), with only one G>T/C>A substitution, a class commonly associated with oxidative guanine damage (Figure 3E, S3B, C). These results are qualitatively consistent with previous studies reporting predominantly transition-based mtDNA mutagenesis during aging^25^, although our sequencing approach does not resolve the rare somatic mutations detected by error-corrected sequencing methods. Together, these findings indicate that there is no generalized age-associated increase in moderate-frequency mtDNA heteroplasmy across the tissues examined. However, they do not exclude the accumulation of rare somatic mutations, oxidative DNA lesions, or structural mtDNA alterations.

The absence of a substantial mutational burden or change in mtDNA content and ETC proteins in aged tissues suggests that ETC function is not broadly compromised with age. To test this directly, we performed respirometry on mitochondria isolated from the frozen tissues used in this study (Figure 3F). As mitochondria isolated from frozen tissues are uncoupled due to partial permeabilization ^84^, this assay measures the maximal ETC complex activity, which one would expect to be reduced if mtDNA damage were sufficient to impair complexes encoded by the mitochondrial genome. To this end, each complex was individually assessed by supplying its specific substrates in excess, allowing us to quantify its maximal activity in mitochondria isolated from liver, pancreas, heart, brain and kidney of young and old mice (Figure 3G-I). Across all complexes analyzed, respiration rates for mitochondria isolated from young and old tissues appeared almost identical (Figure 3F), consistent with minimal mtDNA damage. First, NADH-driven complex I activity produced the expected increase in oxygen consumption rate (OCR) in all mitochondria, which was abolished by the complex I and III inhibitors rotenone and antimycin (Figure 3G). However, OCR did not differ between young and old mice within any tissue, indicating that complex I retains full capacity with age and is not impaired by mtDNA mutations (Figure 3G). Similar results were obtained for complex II which was tested by incubation with succinate while simultaneously inhibiting complex I with rotenone. Subsequent inhibition of complex III with antimycin A ablated the signal confirming that the OCR spike is complex II dependent, and no significant difference was observed in any tissue between young and old mice (Figure 3H). Finally, CIV activity was tested using the artificial substrates N,N,N0,N0-tetramethyl-p-phenylenediamine (TMPD) and Ascorbate that act as the electron donor to cytochrome C and re-oxidation agent respectively, followed by Azide treatment to verify complex IV dependence (Figure 3I). Like CI and CII, complex IV maximal activity was not affected in any of the tested tissues (Figure 3I). Together, these findings indicate that the maximal capacity of ETC complexes is largely unchanged with aging in the tissues examined, consistent with the preservation of mtDNA copy number and the absence of a detectable generalized increase in moderate frequency heteroplasmic SNV burden.

### The mitochondrial ETC remodels during aging

We have established that mitochondrial metabolism is a driver of tissue aging and exhibits strong tissue-specificity, as opposed to universal dysregulation. We further found that aging tissues largely preserve mitochondrial genome integrity and confirmed that ETC complexes I, II and IV can operate at full capacity *ex vivo.* Our respiration assays suggest a functional ETC when supplied with supraphysiological substrate concentrations, however, these experiments do not establish whether the ETC reactions, in the context of physiological metabolite concentrations, change in aged tissues (Figure 4A). Thus, we analyzed the redox pairs of ETC-associated reactions to obtain a more physiological assessment of the ETC during aging.

To this end we examined the ratio of NAD⁺/NADH, fumarate/succinate, and ATP/ADP, reflective of complexes I, II, and V activities, respectively (Figure 4A). Moreover, other reactions embedded in the inner mitochondrial membrane that feed electrons into the ETC, such as by GPD2 and DHODH, were monitored by the DHAP/G3P and orotate/dihydroorotate (DHO) ratios, respectively (Figure 4A). Given the dogma of mitochondrial dysfunction with aging, we first assessed how dysfunction of each of the complexes would impact the observed metabolite ratios on a whole-cell scale. Treatment with rotenone, malonate, antimycin A, or oligomycin, which inhibit complexes I, II, III or V, respectively, significantly reduced the ratios of NAD⁺/NADH, fumarate/succinate, DHAP/G3P, Orotate/DHO, and ATP/ADP ratios in whole cell lysates (Figure 4B-F). Therefore, if aging causes dysfunction of these mitochondrial reactions in tissues, one might expect to observe a decrease in these ratios at the whole tissue level.

However, our data reveal a striking lack of change, and in some tissues an increase, in these ratios upon aging (Figure 4B-F), underscoring remodeling of mitochondrial function, as opposed to overt dysfunction, with age. With sexes combined, the NAD⁺/NADH ratio, which reflects complex I activity, increased in muscle and pgWAT, modestly increased in heart and kidney, and was unchanged in other tissues (Figure 4B). These changes were directionally concordant between sexes (Figure S3D-K). Combined sex analysis of the fumarate/succinate ratio, which reflects complex II activity, decreased in pancreas, spleen, and heart, increased in brain, and was unchanged in other tissues (Figure 4C). This was one of only three reactions with opposing sex-specific trends, as the ratio increased in aged male brain but not female brain (Figure S3J). Because complex II is reversible^85 86^, the decrease in the ratio in pancreas, spleen, and heart could reflect suppressed succinate oxidation (complex II forward activity) or a shift toward net fumarate reduction, generating succinate (complex II reverse activity).

We next examined two ETC-linked reactions catalyzed by GPD2 as part of the glycerol-phosphate shuttle, and DHODH as part of the *de novo* pyrimidine biosynthetic pathway. The DHAP/G3P ratio, reflective of GPD2 activity, was significantly reduced in spleen and brain, and elevated in pgWAT, with no change in other tissues, consistent with a stable capacity of the ETC to accept electrons from this reaction (Figure 4D). GPD2 exhibited a notable sex-dependence in its aging trends, with the DHAP/G3P ratio decreased in aged male pancreas and trending in the opposite direction in aged female pancreas (Figure S3E). The orotate/DHO ratio, reflective of DHODH activity, was significantly reduced in pancreas, muscle, and spleen, while all other tissues maintained stable ratios, with no sex-dependent trends observed (Figure 4E, S3D-K). Notably, spleen was the only tissue with significant reductions in both ETC-linked reactions, whereas every other tissue that displayed a significant change in one ratio had no change in the other, suggesting that regulation of these ratios reflects pathway-specific adaptations of the ETC, as opposed to generalizable ETC dysfunction.

Finally, to assess overall tissue energetic state, we examined ATP/ADP ratios. Consistent with the absence of a global energetic crisis with aging, ATP/ADP ratios were unchanged in most tissues and even elevated in liver, with only pancreas and spleen showing a modest reduction (Figure 4F). This reaction contained the third sex-dependent trend in which the ATP/ADP ratio increased in male aged pgWAT but was unchanged in females (Figure S3I). Together, these findings indicate largely overlapping ETC remodeling signatures between sexes alongside pronounced tissue-specific differences. No two tissues showed identical remodeling of ETC-linked reactions, underscoring the context-dependent nature of aging mitochondrial metabolism signatures.

Mechanistically, changes in flow of electrons through the ETC could mediate the observed differences in these redox reactions. In mammals, electron flow can be diverted to fumarate, instead of oxygen, as a terminal electron acceptor in scenarios of hypoxia or when rhodoquinone (RQ) is the electron carrier (Figure 4A)^85^. The RQ directed configuration of the ETC bypasses complexes III-IV, profoundly altering mitochondrial function by reducing ROS and ATP production, and triggering succinate accumulation due to complex II reversal ^85^. To examine if changes in electron carrier abundance contribute to the observed ETC-remodeling in aged tissues, we measured UQ and RQ levels in mitochondrial fractions isolated from young and old mice (Figure 4G, P). Mitochondria of aged liver, spleen, heart and kidney contained significantly more UQ compared to their young counterparts (Figure 4H-O). The kidney, which had the highest UQ levels of all tissues (Figure S4A) also exhibited the strongest age-dependent increase (>2-fold old vs young) (Figure 4O) followed by the spleen and liver (Figure 4K, H). Notably no tissue had significantly reduced UQ levels in our combined analysis (Figure 4H-O), although a significant decrease in the female pgWAT was observed in our sex-stratified analysis (Figure S4H). The female-specific depletion the pgWAT was the only instance of sex-specific UQ regulation, which was otherwise remarkably similar between males and females in all other tested tissues (Figure S4C-J). RQ was detected in four out of eight tissues, consistent with its previously reported tissue-specificity in mice (Figure S4B)^85^ . Interestingly, the age dependent regulation of RQ across tissues was distinct from that of UQ. We found RQ to be significantly depleted in the mitochondria of pgWAT and brain, unchanged in the pancreas, and increased in mitochondria of aged kidney (Figure 4Q-T). The observed increase in RQ levels in the aged kidney was solely driven by the females, which exhibited an almost 3-fold increase, with males displaying no significant change (Figure S4N). In contrast, RQ was significantly reduced in the pancreas of aged male mice, but unchanged in aged females, indicating that RQ might undergo more sex-specific remodeling during aging than UQ (Figure S4K).

Collectively, our data reveal numerous examples of ETC-dependent metabolic remodeling with age that is highly tissue-specific and further tuned by sex. Classical aging hallmarks such as NAD⁺/NADH imbalance or an energetic crisis were not observed as common signatures across tissues. Instead, the fumarate/succinate ratio emerged as the most consistent indicator of age-dependent mitochondrial metabolome rewiring, being significantly altered in four of eight tissues analyzed. Interestingly, this redox pair is regulated by complex II, the only ETC complex fully encoded by the nuclear genome and not subject to direct exposure to oxidative damage inside the mitochondrial compartment. Thus, aging is associated with tissue-specific changes in mitochondrial function, as opposed to overt dysfunction, with strong implications for ETC remodeling as a contributor to these aging-associated transformations.

## Discussion

The global population is rapidly aging, increasing the incidence of age-related diseases including cardiovascular disease, neurodegeneration, obesity, and cancer. Among the established hallmarks of aging, mitochondrial dysfunction has long been considered a central driver of the aging process, dating back to Harman’s free radical theory of aging proposed in the 1970s. Consequently, much of the field has focused on mitochondrial bioenergetics, mitochondrial DNA damage, and ROS as key determinants of aging. In contrast, far less is known about how aging affects the broader metabolic functions of mitochondria, and if mitochondrial function changes in a tissue-specific manner.

Here, we sought to address this gap by systematically investigating mitochondrial function across multiple tissues and both sexes in aged mice. We found that mitochondrial metabolism is extensively remodeled during aging, and these alterations are a contributor to tissue aging trajectories. Importantly, mitochondrial metabolism of individual tissues follows distinct aging trajectories, with pgWAT displaying a particularly unique aging phenotype compared to other tissues. One possible explanation for the distinct behavior of pgWAT is its exceptional metabolic plasticity. In addition to serving as the primary site of energy storage, white adipose tissue undergoes aging-induced hypertrophy, changes in immune cell infiltration, and fibrosis, ^87,88^ . Together, these processes may contribute to the distinctive metabolic program in mitochondria of the adipose tissue with age.

Consistent with this concept, mitochondrial metabolites typically attributed to aging such as ATP, NAD⁺, and GSH were not uniformly depleted, but instead exhibited tissue-specific regulation (Figure 2L-N). These findings agree with recent metabolomics studies in both mice and humans that also did not observe a universal decline in these metabolites ^56 57,76^. Thus, we conclude that aged tissues do not undergo a general bioenergetic or redox crisis as it relates to mitochondrial function.

The free radical theory of aging proposes that ETC-derived ROS progressively damage mtDNA, contributing to a self-reinforcing cycle of mitochondrial dysfunction. However, recent error-corrected sequencing studies suggest that the age-associated accumulation of somatic mtDNA mutations is dominated by transitions rather than substitutions commonly associated with oxidative guanine damage^25^. Consistent with this distinction, our sequencing analysis did not reveal a generalized increase in moderate frequency heteroplasmic SNVs across aged tissues, and the qualifying variants were predominately transitions. These findings are compatible with largely preserved ETC respiratory activity observed in our study, and do not establish a causal relationship between mtDNA sequence variation and mitochondrial function. Importantly, rare somatic mutations, oxidative DNA lesions, and large-scale mtDNA rearrangements remain outside the scope of our sequencing analysis. Thus, our findings support tissue-specific remodeling of mitochondrial metabolism without a detectable generalized increase in moderate-frequency mtDNA heteroplasmy.

Without substantial observations in mtDNA alterations, our data notably demonstrate biochemical alterations in mitochondrial function with age. Among the two most consistent alterations in ETC-associated redox pairs were an increase in the NAD/NADH ratio in skeletal muscle, heart, pgWAT, and kidney, and a reduced fumarate/succinate ratio in the pancreas, spleen, and heart. These changes are consistent with preserved complex I activity and raise the intriguing possibility that, in some tissues, complex II activity may become partially rewired toward fumarate reduction rather than succinate oxidation. Furthermore, in line with remodeling of the ETC with age, we also observed differences in the electron carrier composition of young versus old mitochondria. Mammalian mitochondria employing distinct electron carriers are primed to serve a unique repertoire of functions^85^. Accordingly, quantifications of UQ and RQ in mitochondrial fractions from multiple tissues revealed that UQ either increased or remained unchanged in tissues, whereas RQ exhibited more heterogeneous regulation, decreasing in pgWAT and brain while increasing in kidney. Differential regulation of UQ and RQ biosynthesis across tissues with age may provide mechanistic insight into functional differences in mitochondria across tissues during aging and should be addressed in future studies.

Mitochondria are increasingly recognized as highly specialized organelles whose morphology, ultrastructure, proteome, and function vary substantially across tissues and even within individual cells ^89,90^. Our findings suggest that this diversity also extends to mitochondrial metabolism during aging. This comprehensive resource reveals extensive remodeling of mitochondrial function, rather than uniform mitochondrial dysfunction with age, and a particular standout signature of changes in mitochondrial function observed in the aging adipose tissue. Canonical signatures of mitochondrial aging, including declines in NAD⁺ and ATP, were rare and restricted to individual tissues rather than representing universal hallmarks of aging. Moreover, although some tissues exhibited evidence of increased oxidative stress, we found no indication of a global age-associated redox crisis. Together with recent metabolomics studies demonstrating pronounced tissue-specific metabolic aging, our data support a model in which mitochondrial aging is dominated by adaptive, tissue-specific metabolic reprogramming, rather than a conserved decline in mitochondrial function.

## Limitations of the study

Our study was conducted in murine tissues, and the extent to which our findings translate to human aging remains unclear. Our LC–MS approach captures steady-state metabolite abundances at a single time point and therefore cannot directly assess changes in metabolic flux or ETC reaction rates. The collected rate of ETC complexes were analyzed *ex vivo* using supraphysiological substrate concentrations. Although these assays indicate that respiratory capacity supported by complexes I, II, and IV is largely preserved with age, it remains unclear whether aged mitochondria maintain comparable ETC activity *in vivo* in conditions of physiological substrate concentrations. Additionally, mitochondria isolated from frozen tissues become partially uncoupled, which prevented us from assessing membrane potential and ATP-linked respiration. Our mtDNA sequencing analysis was limited to moderate frequency heteroplasmies and could not reliably detect rare somatic mutations known to accumulate with age. Although the detected variants were predominantly transitions, these findings do not exclude the accumulation of oxidative DNA lesions or structural alterations in the mitochondrial genome, neither of which was directly assessed. Finally, the cross-sectional design of our study precludes distinguishing inherited or pre-existing heteroplasmies from mutations acquired during aging.

## Acknowledgements

We thank all members of the Spinelli lab for their insightful discussions and contributions to the project design and execution of the work.

## Author Contributions

N.G, M.J, N.R.H, A.E.J, M.K, C.E.S, T. D, I.U.V, P.V, J.V and Y.D assisted in tissue harvesting and processing. N.G, M.J and I.U.V performed LCMS and subsequent data analysis. N.G and M.J performed respiration assays. N.G. D.F.P, J.H and M.K performed DNA isolation experiments and qPCRs. N.G and Y.D performed western blot experiments O.A performed bioinformatical data analysis. R.S.I performed DNA sequencing analysis. J.B.S, N.G, and M.J designed and planned experiments and wrote the manuscript. J.B.S acquired funding for the work and oversaw all studies and data interpretation.

## EXPERIMENTAL MODEL AND SUBJECT DETAILS

### Animals

9-week-old male and female wild-type C57BL/6J mice (RRID:IMSR_JAX:000664) were acquired from the Jackson Laboratory for the young cohort of this study. 70-week-old male and female wild-type C57BL/6J mice (RRID:IMSR_JAX:000664) were also acquired from the Jackson Laboratory and aged 15 additional weeks in-house before the study. We selected these time points based on the typical age of sexual maturity in C57BL/6J mice (5–8 weeks) and their reported median lifespan of 28 months, allowing us to compare sexually mature young mice at 9 weeks with aged mice at 85 weeks, corresponding to approximately 70% of their median lifespan. Animals were housed in the UMass Chan Medical School DiMare Center Animal Facility and maintained according to the Spinelli Lab protocol (PROTO202200067). The animals used in the study were wild-type and healthy, kept on the same diet. Up to 5 mice total being housed together withing their age group. in one cage. Any protocol concerning mouse work was approved by the Institutional Animal Care and Use Committee (IACUC) and the University of Massachusetts Chan Medical School (UMCMS) Institutional Biosafety Committee (IBC).

Mice were euthanized between 10am and immediately dissected and examined for potential confounding factors, including the presence of tumors. Tissues were excised within 5 min, snap-frozen in liquid nitrogen, and stored at −80°C until further processing.

## METHOD DETAILS

### Polar metabolite isolation from tissues

Tissue was powderized under liquid nitrogen by mortar and pestle and an aliquot of approximately 10 mg of tissue powder was moved into a new Eppendorf tube for polar metabolite extraction. The samples were vortexed in 800 µL of pre-cooled 60:40 LC-MS-grade methanol: HPLC-grade water (Sigma) for 10 minutes at 4°C in a cold room. The samples were put back on ice and 500 µL of pre-cooled LC-MS grade chloroform (Sigma) was added to each tube before being vortexed at 4°C for another 15 minutes. Samples were centrifuged at 4°C at 21,300 x g for 10 minutes to create three distinct layers. The top layer contained the extracted polar metabolites and was transferred to a new Eppendorf tube where it was stored at -80°C until it was ready to be dried down in a Refrigerated CentriVap Benchtop Vacuum Concentrator using a CentriVap-105 Cold Trap (Labconco). The bottom layer in the tube contained the non-polar metabolites and was discarded. The protein layer was all that remained and was vortexed at 4°C for 10 minutes with 500 µL of 10x RIPA Lysis Buffer (10 mM EDTA, 1.5 M NaCl, 0.5 M Tris-HCl, 2.5% deoxycholic acid, 10% NP-40, pH 7.4, (Sigma) diluted 1:10 in MilliQ water with cOmplete EDTA-free protease inhibitor (Sigma)). The protein samples were then centrifuged at 4°C for 10 minutes at 21,300 x g. The Pierce BCA Protein Assay Kit (Life Technologies) was used to calculate the protein concentrations for each sample and used to determine the re-suspension volume of HPLC-grade water to be added to each sample to ensure equal loading of 1 µg/µL on the LC-MS.

### ETC inhibition in 143B cells

143B osteosarcoma cells were seeded at (1*10^6) cells per well in 2 mL DMEM supplemented with 10% fetal bovine serum (FBS) and penicillin–streptomycin (100 U/mL penicillin and 100 µg/mL streptomycin) in 6-well plates and cultured for 24 h. Cells were then treated for 6 h with vehicle or inhibitors targeting distinct components of the electron transport chain (ETC): rotenone (500 nM; Complex I), malonate (5 mM; Complex II), antimycin A (100 nM; Complex III), or oligomycin (500 nM; Complex V). Following treatment, cells were placed on ice, washed twice with ice-cold phosphate-buffered saline (PBS), and rapidly quenched on dry ice. Polar metabolites were extracted by adding 500 µL of ice-cold 80% methanol to each well, followed by incubation at −80°C for at least 15 min. Cells were scraped on dry ice and transferred to 1.5 mL microcentrifuge tubes. Wells were rinsed with an additional 300 µL of ice-cold 80% methanol, and the rinse was combined with the corresponding sample. Extracts were vortexed for 10 min at 4°C and centrifuged at maximum speed for 10 min at 4°C. The clarified supernatants were transferred to fresh microcentrifuge tubes, dried to completion using a SpeedVac concentrator, and stored at −20°C until LC–MS analysis.

### Isolation and purification of mitochondria from tissues

All tissue was first powderized in liquid nitrogen using a mortar and pestle. Approximately 100 mg of tissue powder was aliquoted to use for mitochondrial isolation. The tissue powder was transferred to an ice-cold homogenizer with 2 mL of ice-cold isolation buffer (0.2 M Sucrose, 10 mM Tris Base, 1 mM EGTA/Tris, in MilliQ H_2_O, pH to 7.4 using 1 M HEPES). Each sample was dounced 30 times in a PTFE glass tissue grinder (VWR) and transferred to a new 2 mL Eppendorf tube. The tubes were centrifuged at 4°C at 600 x g for 10 minutes. The supernatant was moved into a new tube and centrifuged again at 4°C at 7,000 x g for 10 minutes. The supernatant was discarded after this step, and the mitochondrial pellets were washed with 2 mL of isolation buffer and re-pelleted at 4°C at 7,000 x g for 10 minutes. The supernatant was again discarded, and the pellets were washed with 1 mL of isolation buffer. A 25 µL aliquot was taken and transferred to a new tube to later be used for protein quantification. All tubes were centrifuged once more at 4°C at 7,000 x g for 10 minutes, after which their supernatants were removed. All samples and aliquots for protein quantification were stored at -80°C.

### Western blotting

Tissue samples and mitochondrial pellets were lysed in 1× RIPA Lysis Buffer (diluted 1:10 from a 10× stock, Sigma) supplemented with cOmplete EDTA-free protease inhibitors (Sigma) and clarified by centrifugation. Protein concentrations were determined using the Pierce BCA Protein Assay Kit (Life Technologies). Equal amounts of protein (20 µg per lane) were separated on 4–20% Tris-Glycine Novex gels (Invitrogen) and subsequently transferred to 0.45 µm PVDF membranes (Sigma). Membranes were incubated with the following primary antibodies, each diluted 1:1,000 in 5% BSA: Total OXPHOS Rodent WB Antibody Cocktail targeting NDUFB8, SDHB, UQCRC2, MT-CO1, and ATP5A (Abcam), anti-vinculin (Abcam), anti-TOM20 (Abcam), and anti-catalase (Cell Signaling Technology). HRP-conjugated anti-rabbit and anti-mouse IgG secondary antibodies (Cell Signaling Technology) were each diluted 1:5,000 in 5% milk. Blots were developed using SignalFire ECL Reagent (Cell Signaling Technology).

### Electron flow assay on mouse tissues

Electron flow assays were performed using a Seahorse XF96 Flux Analyzer as previously described by Acin-Perez et al. (2020) ^84^. Briefly, mitochondria were isolated from frozen tissue homogenates using our standard mitochondrial isolation protocol with 1× mitochondrial isolation buffer (70 mM sucrose, 210 mM mannitol, 5 mM HEPES, 1 mM EGTA, and 0.5% [w/v] fatty acid-free BSA; pH 7.2). Mitochondrial protein content was quantified using a BCA assay. Mitochondrial pellets were resuspended in mitochondrial assay solution (MAS) buffer (70 mM sucrose, 220 mM mannitol, 5 mM KH₂PO₄, 5 mM MgCl₂, 1 mM EGTA, and 2 mM HEPES; pH 7.2). Mitochondria (5 µg of protein per well) were loaded onto the assay plate and centrifuged at 2,000 × g for 10 min at 4°C. Warm MAS buffer (155 µL) was then added to each well, and the plate was placed in the analyzer. Reagents were injected sequentially to achieve the following final concentrations in each well: port A, NADH (1 mM) or succinate (10 mM) plus rotenone (2 µM); port B, rotenone (2 µM) plus antimycin A (4 µM); port C, TMPD (0.5 mM) plus ascorbate (1 mM); and port D, sodium azide (50 mM).

### mtDNA quantification by qPCR and preparation for sequencing

Genomic DNA (gDNA) was isolated from mouse tissues using the Qiagen Blood and Tissue Kit according to the manufacturer’s instructions and diluted to 10 ng/µL.

### Quantification of mtDNA by qPCR

Tissue mtDNA levels were determined by qPCR as described by Malik et al. (2016) ^91^. Reactions were performed in a total volume of 10 µL containing 10 ng of gDNA, SYBR Master Mix, and 400 nM of each primer, using either the mitochondrial primer pair (forward: CTAGAAACCCCGAAACCAAA; reverse: CCAGCTATCACCAAGCTCGT) or the B2M primer pair (forward: ATGGGAAGCCGAACATACTG; reverse: CAGTCTCAGTGGGGGTGAAT).

Cycling conditions consisted of an initial incubation at 95°C for 5 min, followed by 40 cycles of denaturation at 95°C for 10 s and combined annealing and extension at 60°C for 30 s. These cycles were followed by melting analysis at 95°C for 5 s and 65°C for 60 s. Relative mtDNA levels were calculated using the ΔΔCt method.

### Amplification of mtDNA for next-generation sequencing

Before sequencing, mtDNA was amplified from gDNA using two overlapping primer sets as described by Quispe-Tintaya et al. (2013) ^92^. Each 50 µL reaction contained 50 ng of gDNA, NEB Q5 High-Fidelity DNA Polymerase, and 500 nM of each primer from either primer set 1 (forward: AGCAAAAGCCCACTTCGCCA; reverse: GGTTGGCCCCCAATTCAGGT) or primer set 2 (forward: ACCTGAATTGGGGGCCAACC; reverse: TGGCGAAGTGGGCTTTTGCT), yielding 8.6 kb and 8 kb amplicons, respectively. Cycling conditions consisted of initial denaturation at 98°C for 30 s, followed by 30 cycles of denaturation at 98°C for 10 s and combined annealing and extension at 72°C for 4 min. A final extension was performed at 72°C for 5 min. The two mtDNA amplicons were mixed at a 1:1 molar ratio.

## Mitochondrial DNA sequencing and variant analysis

Paired-end Illumina reads were aligned to the mouse mitochondrial reference genome (mm10 chrM; 16,299 bp) using BWA-MEM (v0.7.17). Candidate single-nucleotide variants (SNVs) were identified using GATK Mutect2 (v4.6.2.0) in mitochondrial mode and LoFreq (v2.1.5), with LoFreq applied to reproducibly subsampled alignments at approximately 30,000x coverage. Variants near the circular mitochondrial reference boundary were additionally assessed using a reference sequence shifted by 8,000 bp.

Heteroplasmy was independently quantified from full-depth alignments using Samtools (v1.23) mpileup, requiring a minimum base quality of Q30 and correcting for overlapping paired-end reads. The primary analysis included SNVs with allele frequencies ≥1% and <95%, at least 1,000 high-quality nucleotide observations, support from at least one alternate allele read in each alignment orientations, and a passing call from at least one variant caller. Variants were excluded if they overlapped PCR primer-binding sites or their 5-bp flanks, were within 10 bp of complex variants flagged by Mutect2 or exhibited a difference of ≥1 percentage point disagreement between caller-reported and independently calculated allele frequencies. Sensitivity analyses were also performed using relaxed filtering criteria that omitted the exclusions for proximity to complex variant calls and discrepancies between caller-reported and independently calculated allele frequencies, while retaining the primary heteroplasmy, sequencing depth, bidirectional read support, and primer-site exclusion criteria.

Qualifying SNVs were annotated using the mouse mitochondrial reference genome (NC_005089.1), with protein-coding consequences determined using the vertebrate mitochondrial genetic code. Substitution spectra were calculated from distinct genomic SNVs, defined by the combination of genomic position, reference allele, and alternate allele. Each distinct SNV was counted once regardless of its recurrence across samples, and complementary substitutions were collapsed into six pyrimidine-oriented classes.

## Statistical analysis of mitochondrial SNV burden

Heteroplasmic SNV burden was defined as the number of qualifying SNVs detected per tissue sample. Young and aged mice were compared separately within each tissue using two-sided, sex-stratified permutation tests (10,000 permutations). P values were adjusted across the four tissue comparisons using the Benjamini-Hochberg procedure. Sensitivity analyses evaluated alternative heteroplasmy thresholds (0.5%, 2%, and 5%), variants supported by both callers, less restrictive variant-filtering criteria, exclusion of a recurrent heteroplasmy, and exclusion of a sample with abnormal sequencing coverage.

### Isolation of UQ/RQ from purified mitochondria

Mitochondria were isolated and purified as described above to produce mitochondrial pellets. The pellets were kept on dry ice and then vortexed in 500 µL of 99.9% LC-MS-grade methanol (Sigma) 0.1% HCl (Sigma) at 4°C for 10 minutes in the cold room. The samples were returned to the dry ice where 500 µL of LC-MS-grade hexane (Honeywell) was added and vortexed again at 4°C for 10 minutes. All samples were centrifuged at 4°C at 21,300 x g for 10 minutes to create three distinct layers, in which the top layer contained the non-polar metabolites of UQ and RQ, and the bottom two layers were discarded. This top layer was transferred into a new Eppendorf tube and stored at -80°C until ready to be dried down in a Refrigerated CentriVap Benchtop Vacuum Concentrator using the CentriVap-105 Cold Trap (Labconco).

### Quantification of protein in the mitochondrial pellets

Samples set aside for protein quantification were resuspended in 25-250 µL of 10x RIPA Lysis Buffer (10 mM EDTA, 1.5 M NaCl, 0.5 M Tris-HCl, 2.5% deoxycholic acid, 10% NP-40, pH 7.4, (Sigma) diluted 1:10 in MilliQ water with cOmplete EDTA-free protease inhibitor (Sigma)). The samples were vortexed at 4°C in a cold room for 10 minutes and then centrifuged at 4°C for 10 minutes at 21,300 x g. Protein was quantified using the Piece BCA Protein Assay Kit (Life Technologies) to determine the resuspension volume of LC-MS-grade Methanol (Sigma) with 2 mM HPLC-grade ammonium formate (Honeywell) to load equal material on the LC-MS. Dilution curves were run on the LC-MS for each tissue to confirm the linear range of UQ and RQ detection in the mass spectrometer.

### Absolute quantification of UQ and RQ in young and old mitochondria

UQ and RQ standards were dissolved in 80:20 ethanol: hexane. The RQ standard concentration was determined by measuring the absorbance at 283 nm on a NanoDrop One (Thermo Scientific) and calculated using the Lambert Beer equation. Standard concentrations were validated with a chemically synthesized RQ-9 standard. Then, a dilution curve of each standard was run on the LC-MS. The peak areas of the standards were analyzed on TraceFinder 5.1 (ThermoFisher) with a strict 5 ppm mass tolerance.

### Polar LC-MS Method

Polar metabolites were detected using the Q-Exactive orbitrap mass spectrometer with a HESI II probe and Ion Max source was used attached to a Vanquish Horizon UHPLC system. The LC-MS was cleaned and calibrated weekly using Pierce ESI Ion Calibration Calmix (Thermo Scientific) in both positive and negative ion mode. Samples were run on a SeQuant ZIC-pHILIC 5µm 150 x 2.1mm column (Sigma) connected to a 2.1 x 20mm guard column (Sigma) at the front end. The temperature of the column oven was set to 25°C and the autosampler at 4°C. Buffer A contained 0.1% ammonium hydroxide (Sigma) and 20 mM ammonium carbonate (Sigma) in HPLC-grade water (Sigma). Buffer B contained 100% HPLC-grade acetonitrile (Sigma). The liquid chromatography flow rate was set to 0.15 mL/min. For the first 20 minutes a linear gradient from 80% Buffer B to 20% Buffer B ran, then a linear gradient from 20% Buffer B to 80% Buffer B ran for 0.5 minutes, and ended with the last 7.5 minutes of the run being held at 80% Buffer B. The mass spectrometer ran at full scan (70-1000 m/z) in the polarity switching mode with an additional scan of 220-700 m/z used to improve detection of nucleotides in the negative mode. The additional scan window used a maximum injection time of 80 msec while the full scan used 20 msec for the maximum injection time. The scan resolution was set to 70,000 and the AGC target was 1x10^6^. The spray voltage was set to 4.0 kV, the sheath gas flow rate was set to 10 units, auxiliary gas at 1 unit, and the sweep gas flow was also at 1 unit. The HESI probe was set to 30°C and the heated capillary was at 350°C. 2 µL of sample was injected into the LC-MS.

### UQ/RQ LC-MS Method

UQ and RQ were detected using the Q-Exactive orbitrap mass spectrometer with a HESI II probe and Ion Max source was used attached to a Vanquish Flex UHPLC system. The LC-MS was cleaned and calibrated weekly using Pierce ESI Ion Calibration Calmix (Thermo Scientific) in both positive and negative ion mode. Samples were run on a Ascentis Express C18 (2.7µm) HPLC column (Supelco). The temperature of the column oven was set to 25°C and the autosampler at 4°C. Buffer A contained 60:40 HPLC-grade acetonitrile (Sigma): HPLC-grade water (Sigma), 0.1% LC-MS grade formic acid (Fisher), and 10 mM HPLC-grade ammonium formate (Honeywell). Buffer B contained 9:1:90 HPLC-grade acetonitrile (Sigma): HPLC-grade water (Sigma): HPLC-grade 2-propanol (Sigma), 0.1% LC-MS grade formic acid (Fisher), and 10 mM HPLC-grade ammonium formate (Honeywell). The flow rate was set to 0.5 mL/min and for the first 2.4 minutes a linear gradient ran from 15% to 30% Buffer B. From 2.4 minutes to 3 minutes Buffer B increased from 30% to 48%, then from 3 minutes to 13.2 minutes it increased from 48% to 82%, and then from 13.2 minutes to 13.8 minutes it increased from 82% to 99%. Buffer B was held at 99% from 13.8 minutes to 15.4 minutes, and then finally decreased from 99% to 15% from 15.4 minutes to 20 minutes. The mass spectrometer was run full scan (400-900 m/z) in polarity switching mode. The resolution was set to 70,000, the AGC target was 3x10^6^, and the maximum injection time was set at 200 msec. The HESI source parameters were as follows: sheath gas flow rate at 40 units, aux gas flow rate at 15 units, sweep gas flow rate at 1 unit, and the spray voltage was set to 4 kV. The capillary temperature was 320°C and the aux gas heater temperature was 30°C.

### LC-MS Polar Data analysis

LC–MS chromatograms were imported into Skyline (version 25.1.0.237, MacCross Lab) and analyzed on a tissue-specific basis. Automated peak integration and metabolite annotations were manually inspected for each compound and adjusted where necessary. Measured retention times were verified by comparison with an in-house library of purified metabolite standards. Peak areas were normalized to total ion current (TIC) to account for technical variability. Integrated and normalized metabolite abundances were exported and further analyzed using MetaboAnalyst to perform multivariate and differential analyses, including principal component analysis (PCA) and volcano plot generation, as previously described^93^.

### LC-MS UQ/RQ Data analysis

UQ and RQ metabolomics data was analyzed on TraceFinder 5.1 (ThermoFisher). A strict mass tolerance of 5 ppm was used when integrating peaks according to retention times and fragmentation patterns confirmed by purified standards.

**Figures:** Schematics were created using BioRender.com.

## QUANTIFICATION AND STATISTICAL ANALYSIS

Raw signal values were normalized sample-wise using the median ratio normalization (MRN) method. Metabolites which were not detected in at least one sample in all sample groups were removed from the analyses. Differential metabolite analyses for each tissue were performed using limma (v3.64.1) with the design formula “∼ Age + Sex”. Pearson correlation coefficients of fold change values between tissues were calculated using Python pandas library (v2.3.3).

Statistical significance was assessed using a p-value threshold of 0.05, with multiple hypothesis testing correction applied using the Benjamini–Hochberg method. Fold-change calculations were performed in Microsoft Excel. Data visualization and statistical analyses were conducted using GraphPad Prism version 10.6.1, with the specific statistical tests and sample sizes indicated in the corresponding figure legends. N indicates the number of biological replicates for the given experiment. An outlier test was performed to identify and remove significant outliers from the data set.

PCA was performed on individual mouse metabolite profiles separately for each of the eight tissues, with sexes pooled and with females and males analyzed separately. For each metabolite within a tissue, normalized abundance was expressed as a log₂ ratio relative to the common reference average of young mice for both age groups. Only metabolites with measurements in every mouse within a tissue and with nonzero variance were retained. The same metabolite set was used for the pooled and sex-stratified analyses within each tissue. For each PCA, values were mean-centered and scaled to unit variance across the mice included in that analysis. Missing values were not imputed. Age labels were used to annotate the score plots and assess group separation after PCA.

Age-group separation was summarized by the mean silhouette coefficient calculated from Euclidean distances in either the PC1–PC2 score space or the full standardized metabolite space. Age-associated differences in the full profiles were assessed using Euclidean-distance permutational multivariate analysis of variance (PERMANOVA). The age R² was calculated as the proportion of total multivariate variation attributable to differences between age-group centroids. Within-group dispersion was assessed by comparing each mouse’s distance to its age-group centroid, with distances adjusted for group size. Age and dispersion tests used 49,999 permutations, with permutations restricted within sex for the pooled analyses. P values were adjusted using the Benjamini–Hochberg procedure across the 24 age comparisons and, separately, across the 24 dispersion comparisons.

