## Supplementary material for "Remodeling of mitochondrial function is a tissue-specific hallmark of aging": Figures

### Figure 1 Metabolic aging is highly tissue specific without signs of mitochondrial dysfunction

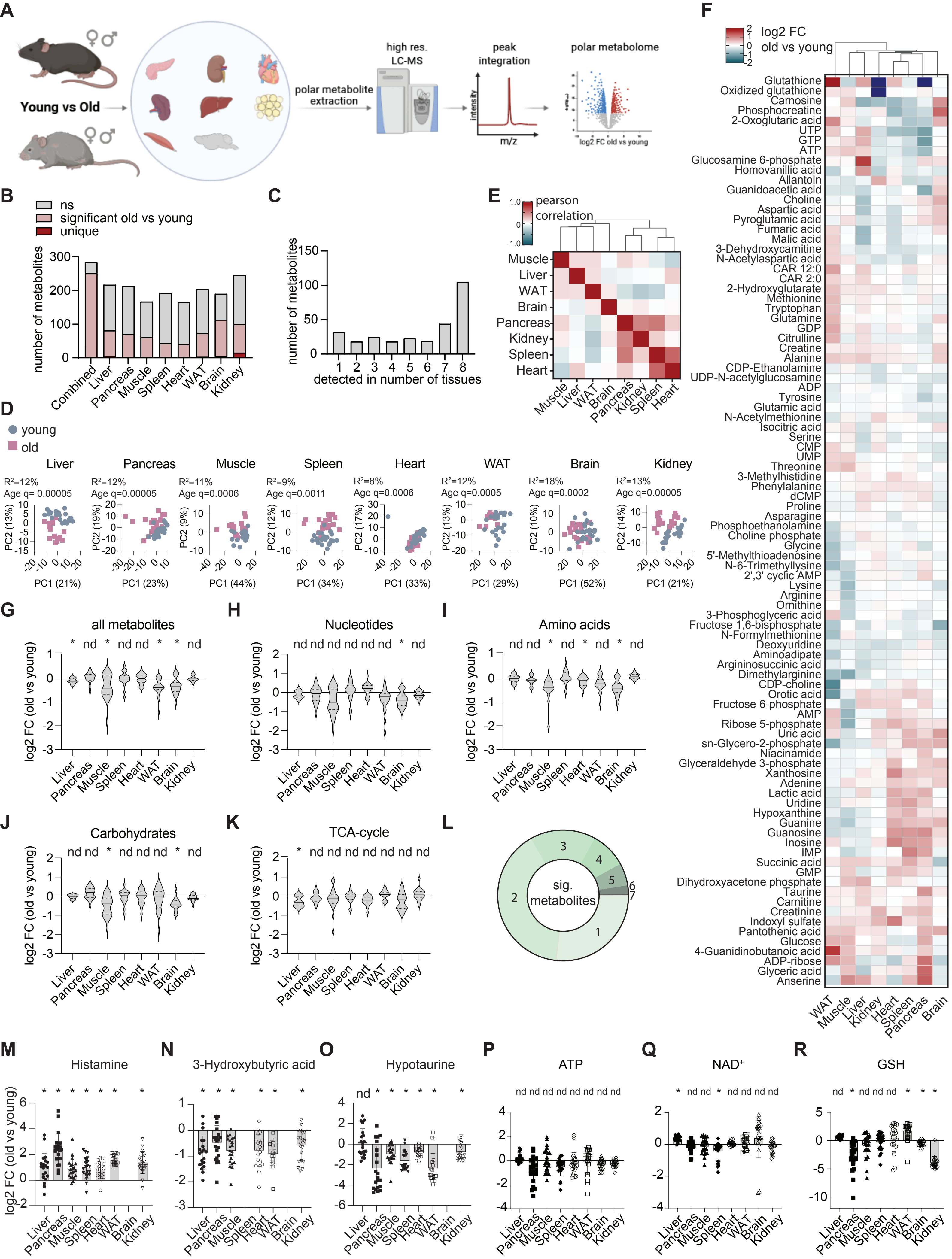

### Figure 2 Remodeling of mitochondrial metabolism instead of mitochondrial dysfunction underlies tissue aging trajectories

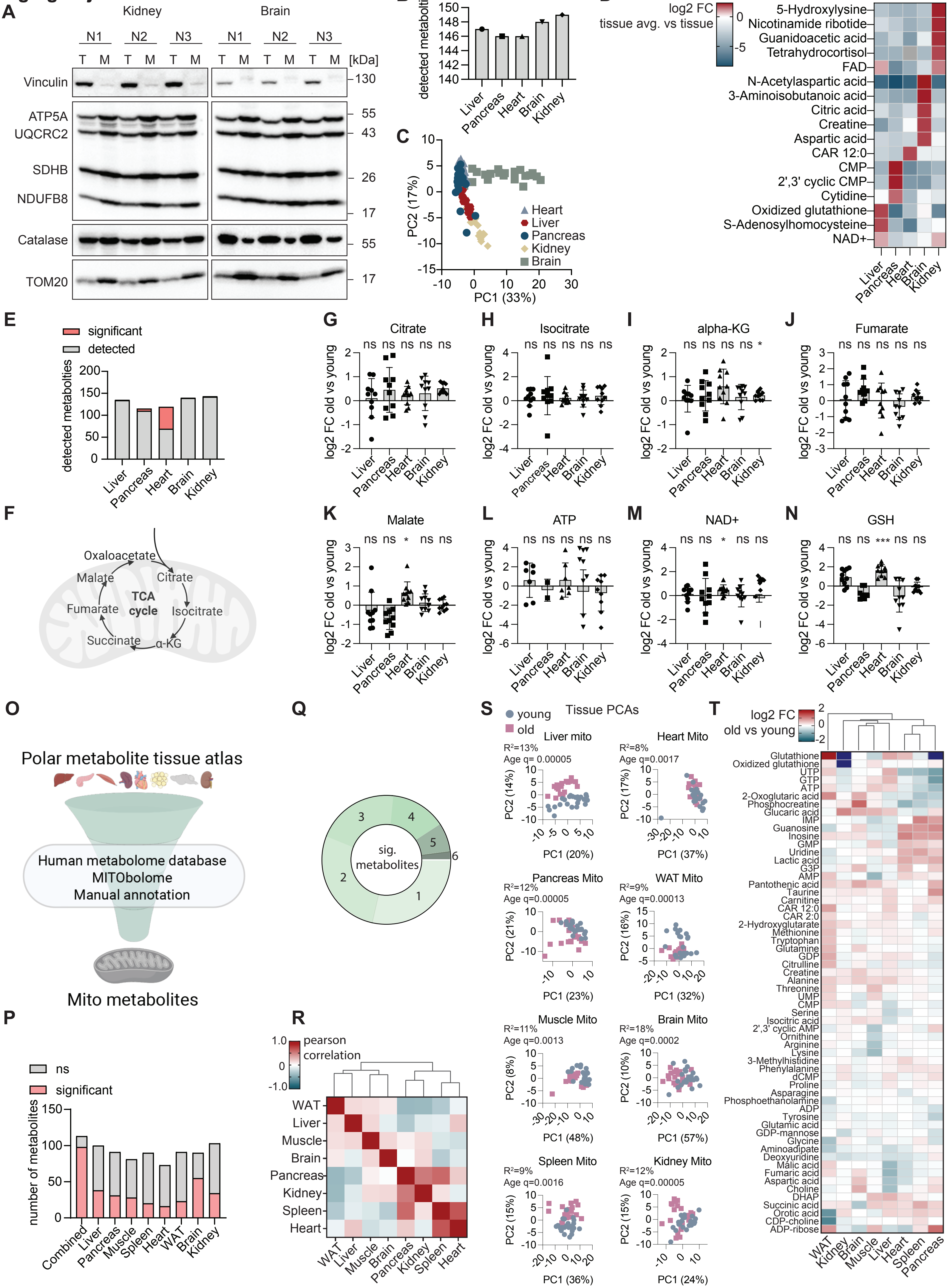

### Figure 3 Mitochondrial genome copy number and detectable heteroplasmic SNV burden are maintained during aging

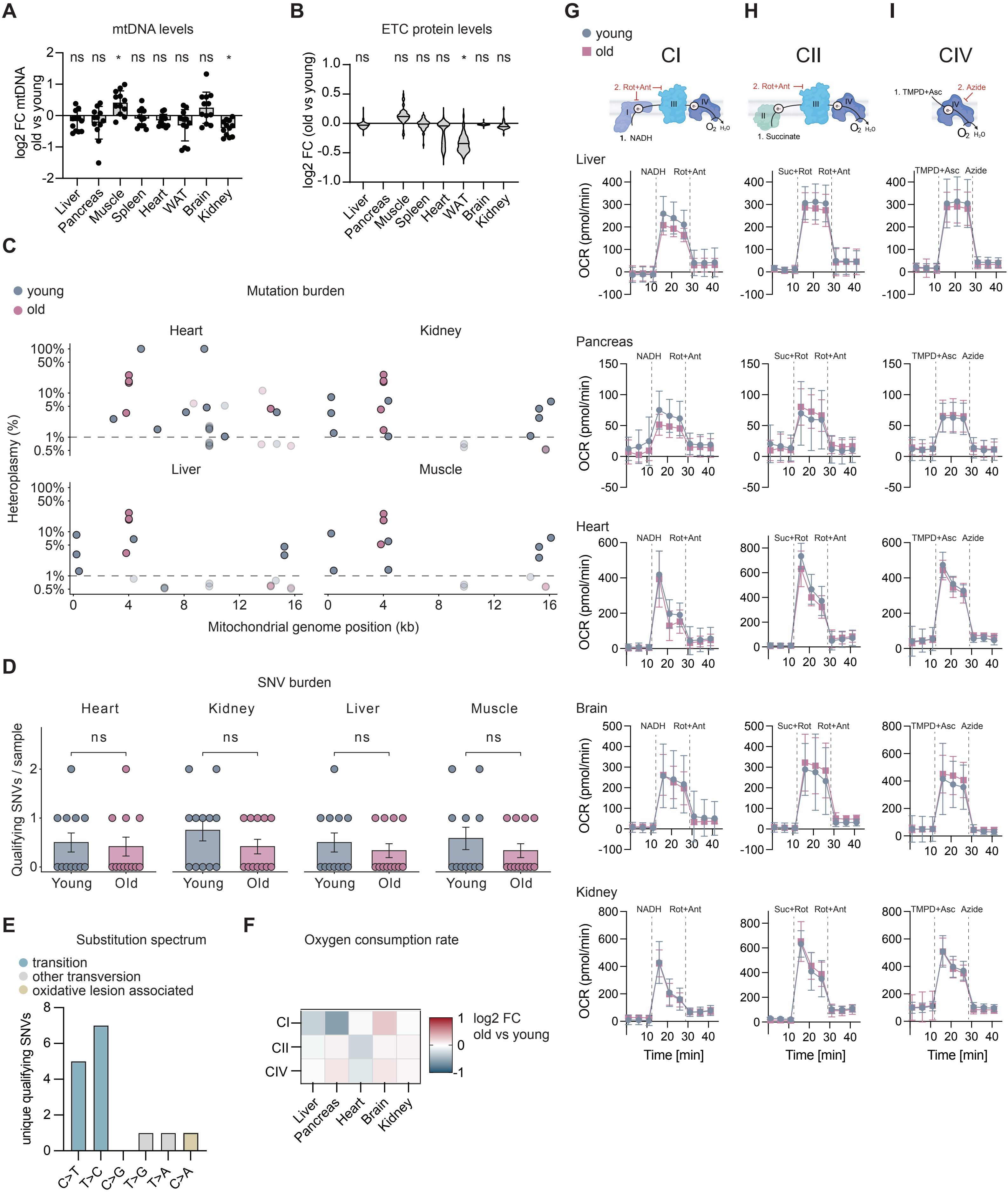

### Figure 4 The mitochondrial ETC remodels during aging

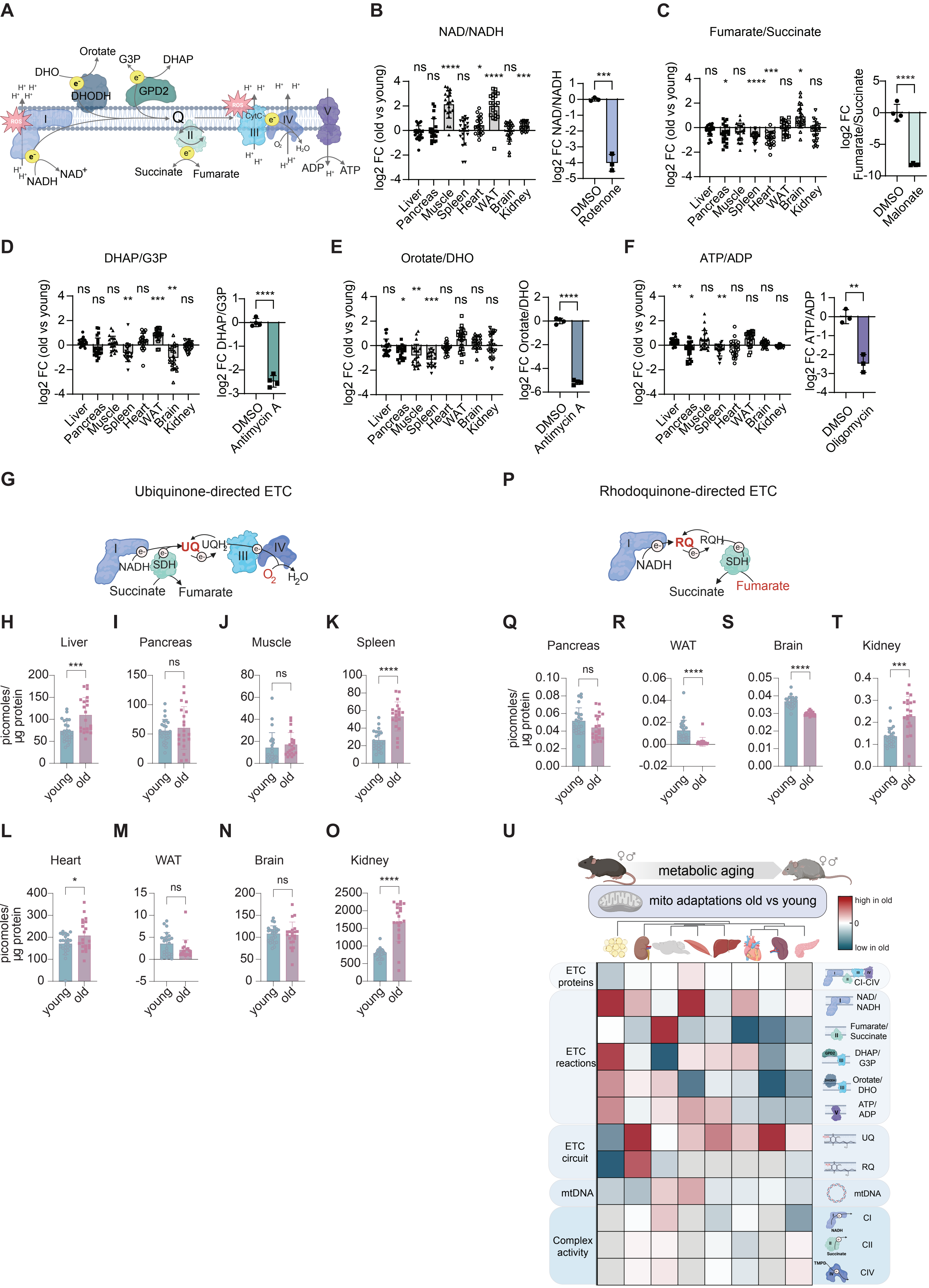

### S1 Metabolic aging is highly tissue specific without signs of mitochondrial dysfunction

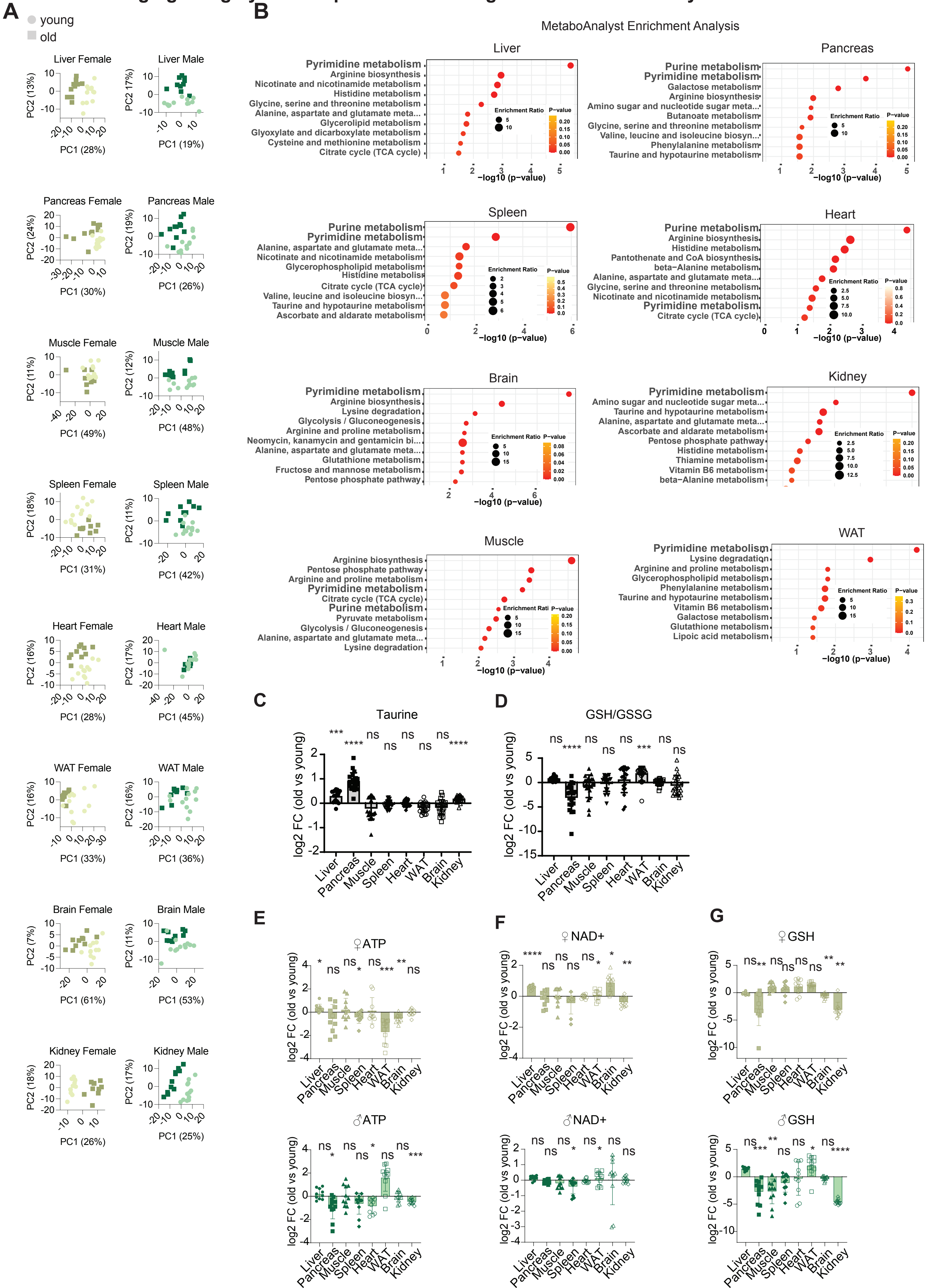

### S2 Remodeling of mitochondrial metabolism instead of mitochondrial dysfunction underlies tissue aging trajectories

**A**

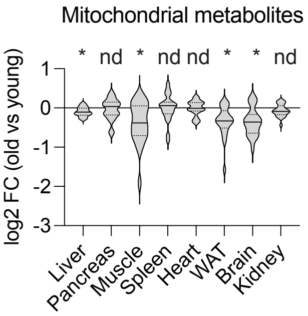


**B**

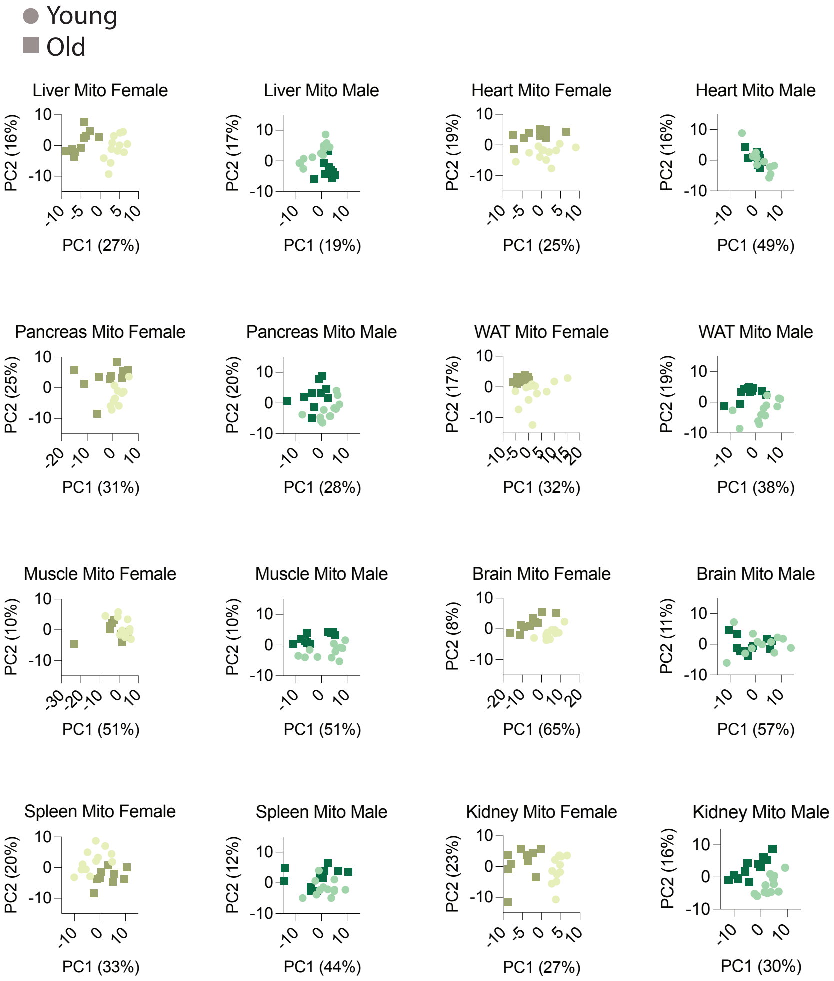

### S3 Mitochondrial genome copy number and detectable heteroplasmic SNV burden are maintained during aging

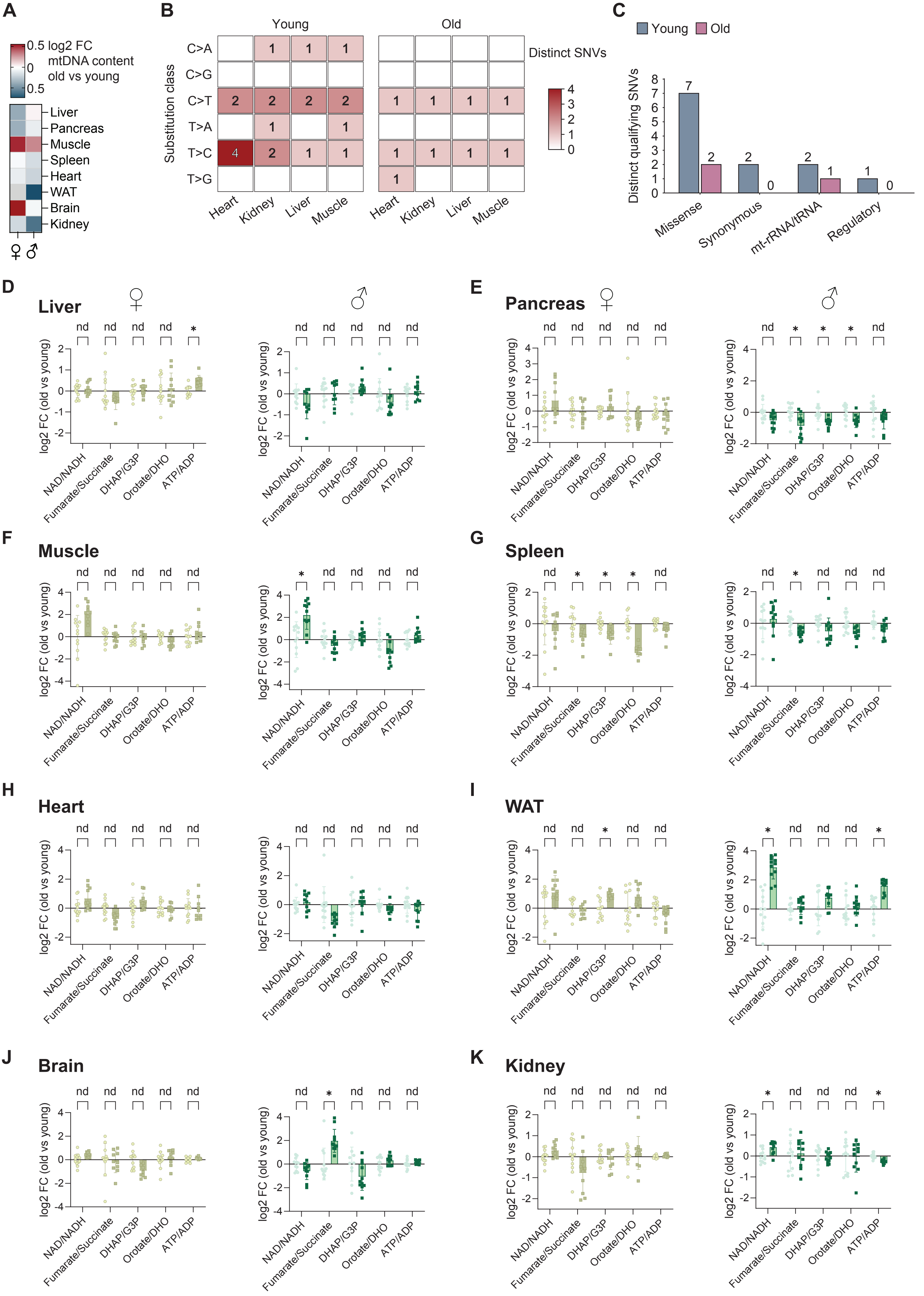

### S4 The mitochondrial ETC remodels during aging

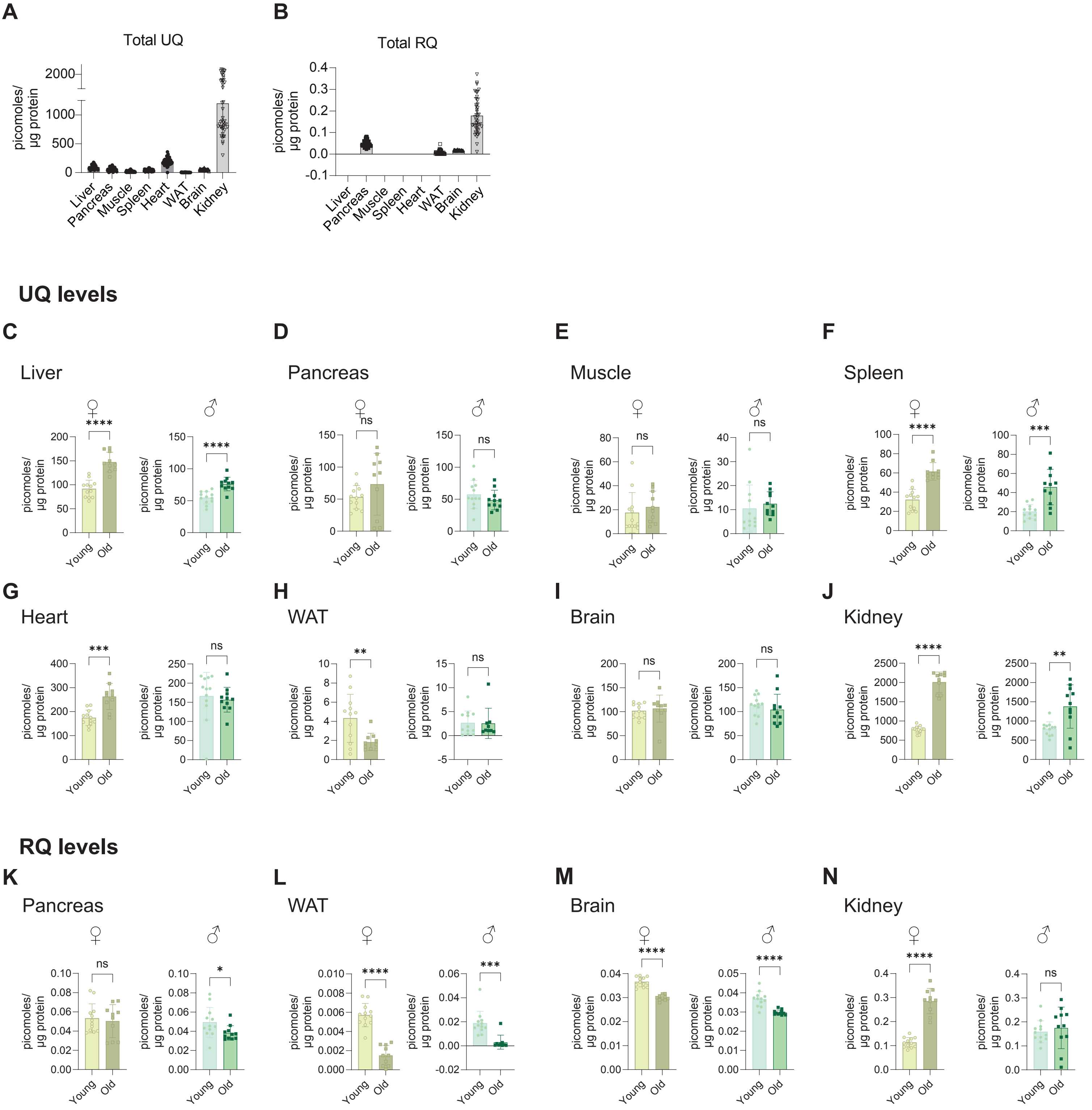
