## Supplementary material for "Remodeling of mitochondrial function is a tissue-specific hallmark of aging": Figure Legends

### **Figure 1.:** **Metabolic aging is highly tissue-specific without signs of mitochondrial dysfunction**

**(A)** Schematics of workflow: Polar metabolites from liver, pancreas, gastrocnemius muscle, spleen, heart, perigonadal white adipose tissue (pgWAT), brain and kidney of young (9-week-old) and aged (85-week-old) female and male C57BL/6J mice were profiled by high-resolution LC–MS (young n=24, old n=23). **(B)** Numbers of metabolites detected across all tissues combined and in each tissue. Pink indicates an FDR-significant age effect, gray a nonsignificant comparison and dark red indicates a unique metabolite, found in only one tissue (n=47). **(C)** Bar plot of metabolite detection frequency. Numbers of metabolites detected in one through eight tissues (n=47). **(D)** Principal component analyses (PCAs) of whole-tissue metabolomes, performed separately for each tissue with sexes combined (young n=24, old n=23). Circles indicate young mice and squares indicate aged mice. R^2^ value indicates fraction of total metabolic variation associated with age. Age q value indicates FDR-adjusted PERMANOVA p-value. **(E)** Pairwise Pearson correlations of tissue-specific log₂ fold changes (aged/young) based on significantly regulated metabolites shown in Figure 1F. **(F)** Hierarchical clustering of metabolite log₂ fold changes across tissues. The whole-tissue differential-abundance analysis modeled age and sex within each tissue using limma. **(G–K)** Distributions of metabolite-level log₂ fold changes for all metabolites, old vs young (young n=24, old n=23) (G), nucleotides (H), amino acids (I), carbohydrates (J) and tricarboxylic acid (TCA) cycle intermediates (K) (Young and old mice were compared separately within each tissue using unpaired Welch’s *t* tests. For each metabolite class or individual metabolite, the eight tissue comparisons were corrected together using the two-stage step-up procedure of Benjamini, Krieger, and Yekutieli at a false discovery rate of 5% (*Q* = 0.05). Each mouse was treated as one biological replicate. * = discovery, nd = no discovery). **(L)** Distribution of age-responsive metabolites by the number of tissues in which each met the significance criterion. **(M–R)** Log2 fold changes between young and old mice (n=47) for histamine (M), 3-hydroxybutyrate (N), hypotaurine (O), ATP (P), NAD⁺ (Q) and reduced glutathione (R) (Young and old mice were compared separately within each tissue using unpaired Welch’s *t* tests. For each metabolite class or individual metabolite, the eight tissue comparisons were corrected together using the two-stage step-up procedure of Benjamini, Krieger, and Yekutieli at a false discovery rate of 5% (*Q* = 0.05). Each mouse was treated as one biological replicate. * = discovery, nd = no discovery).

### **Figure 2.:** **Remodeling of mitochondrial metabolism, instead of mitochondrial dysfunction, underlies tissue aging trajectories**

**(A)** Immunoblots of whole-tissue lysate (T) and mitochondrial-enriched fractions (M) from three kidney and three brain preparations (N1–N3) showing cytosolic vinculin, peroxisomal catalase and mitochondrial ATP5A, UQCRC2, SDHB, NDUFB8, and TOM20. **(B)** Metabolites detected in isolated mitochondrial fractions from liver (147), pancreas (146), heart (146), brain (148) and kidney (149) (n=20) **(C)** PCA of fraction metabolomes with samples identified by tissue ages combined (n=20). **(D)** Relative abundance (log2 FC) of top 17 most tissue specific metabolites across the five mitochondrial fractions compared to the tissue average. **(E)** Metabolite counts of mitochondrial fractions of five tissues, with FDR-significant age-associated changes highlighted in pink (n=20). **(F)** TCA cycle schematic. **(G–N)** Log₂ metabolite fold changes (aged/young) of mitochondrial fractions from five tissues: citrate (G), isocitrate (H), α-ketoglutarate (I), fumarate (J), malate (K), ATP (L), NAD⁺ (M) and reduced glutathione (N) (young n=10, old n=10) (two-tailed unpaired Welch’s-test. Multiple comparisons were corrected across the eight metabolites within each tissue using the two-stage step-up procedure of Benjamini, Krieger and Yekutieli (FDR < 0.05)). **(O)** Selection of mitochondria-associated metabolites from the eight-tissue whole-tissue dataset using the Human Metabolome Database, the MITObolome reference set and manual annotation. **(P)** Numbers of curated metabolites analyzed and classified by age effect, combined and by tissue, FDR-significant age-dependent changes highlighted in pink (young n=24, old n=23). **(Q)** Distribution of age-responsive metabolites by the number of tissues in which each met the significance criterion. **(R)** Pairwise Pearson correlations of tissue-specific log₂ fold changes (aged/young) based on significantly regulated metabolites shown in Figure 2T. **(S)** Within-tissue PCAs of the curated whole-tissue measurements, with sexes combined (young n=24, old n=23). R^2^ value indicates fraction of total metabolic variation associated with age. Age q value indicates FDR-adjusted PERMANOVA p-value. **(T)**. Hierarchical clustering of significant metabolite log₂ fold changes.

**Figure 3.:** **Mitochondrial Genome Copy Number and Detectable Heteroplasmic Single Nucleotide Variant Burden are Maintained During Aging**

**(A)** Age-associated log2 fold change in the mtDNA-to-nuclear DNA ratio across eight tissues, measured by qPCR, (n=12 per age group per tissue), (unpaired two-tailed Welch’s-test) **(B)** Log2 fold change of electron transport chain (ETC) subunit abundance changes in a reanalysis of Yu et al. (2020), an independent proteomics study of five 16-week-old and five 80-week-old mice two-tailed (unpaired Welch’s *t*-tests with Benjamini–Hochberg correction across tissues (FDR < 0.05). *n* = 5 mice per age group). **(C)** Heteroplasmy estimates by mitochondrial genome position in heart, kidney, liver and gastrocnemius muscle from young and old mice (n=12 per age group per tissue). Candidate SNVs with ≥0.5% heteroplasmy passing basic sequencing QC are shown, with opaque points indicating variants meeting the filtering criteria and transparent points indicating excluded candidates. Blue-gray and purple denote young and aged mice, respectively. The dashed line marks 1% heteroplasmy. **(D)** Number of qualifying heteroplasmic SNVs (≥1% and <95% heteroplasmy) in young and aged mice (n = 12 per age group per tissue). Each point represents one sample; bars indicate group means. Comparisons using two-sided, sex-stratified permutation tests with Benjamini-Hochberg correction across tissues (all adjusted P > 0.05). **(E)** Six class substitution spectrum of the 15 distinct qualifying heteroplasmic SNVs. identified across all 96 tissue samples. Each unique genomic substitution was counted once, regardless of recurrence across samples or mice; complementary substitutions were grouped into six pyrimidine-oriented classes. **(F)** Heatmap of log₂ fold changes (aged/young) in substrate-supported oxygen consumption rate (OCR) for complex I, II and IV (n=10 per age group per tissue) **(G–I)** Seahorse XF96 OCR traces from mitochondrial fractions isolated from frozen liver, pancreas, heart, brain and kidney, using 5 µg mitochondrial-fraction protein per well. NADH (1 mM, G) or succinate plus rotenone (10 mM and 2 µM, H) supported electron entry through complex I or II. Followed by rotenone plus antimycin A (2 and 4 µM) to inhibit complex I and III respectively. N,N,N′,N′-tetramethyl-p-phenylenediamine (TMPD) plus ascorbate (0.5 and 1 mM, I) supported cytochrome c oxidase-dependent respiration, followed by sodium azide (50 mM). Statistical differences in inhibitor-sensitive OCR between young and aged mice were assessed using two-tailed unpaired Welch’s *t*-tests. Multiple comparisons were corrected across respiratory complexes I, II and IV within each tissue using the two-stage step-up procedure of Benjamini, Krieger and Yekutieli (FDR < 0.05).

**Figure 4.:** **The mitochondrial ETC remodels during aging**

**(A)** Schematic of the electron transport chain (ETC) reactions and linked metabolite pairs. **(B–F)** Left, log₂ fold changes (aged/young) in whole-tissue NAD⁺/NADH (B), fumarate/succinate (C), dihydroxyacetone phosphate/glycerol 3-phosphate (DHAP/G3P, D), orotate/dihydroorotate (DHO, E) and (ATP/ADP, F) (young n=24, old n=23). Right, the corresponding ratios in 143B osteosarcoma cells treated for 6 h with vehicle (DMSO) or the indicated inhibitor. Cells received 500 nM rotenone (B), 5 mM malonate (C), 100 nM antimycin A (D, E) or 500 nM oligomycin (F) (n=3) (unpaired two-tailed Student’s t-test). **(G)** Schematic of ubiquinone (UQ)-mediated electron transport to oxygen. **(H–O)** Protein-normalized UQ abundance in mitochondrial fractions from liver (H), pancreas (I), muscle (J), spleen (K), heart (L), pgWAT (M), brain (N) and kidney (O) of young and aged mice (young n=24, old n=23) (two-tailed unpaired Welch’s-test). **(P)** Schematic of rhodoquinone (RQ)-mediated electron transfer to fumarate. **(Q–T)** Protein-normalized RQ abundance in pancreas (Q), pgWAT (R), brain (S) and kidney (T) (young n=24, old n=23) (two-tailed unpaired Welch’s-test). **(U)** Heatmap summarizing age-associated changes in ETC proteins, tissue metabolite ratios, quinone abundance, relative mtDNA abundance and substrate-supported OCR. Red indicates higher values in aged mice and blue indicates lower values.

**Supplementary figures**

### **Figure S1.:** **Metabolic aging is highly tissue-specific without signs of mitochondrial dysfunction**

**(A)** PCAs of the whole-tissue metabolome in young and aged mice, performed separately for females (left) and males (right) in each tissue. Circles indicate young mice and squares indicate aged mice (n=12 per age group and gender). **(B)** MetaboAnalyst pathway enrichment analyses by tissue. The horizontal axis shows −log₁₀(P), symbol size indicates the enrichment ratio, and color indicates the P value. **(C, D)** Log₂ fold changes (aged/young) in taurine (C) and the ratio of reduced to oxidized glutathione (GSH/GSSG, D), with sexes combined (young n=24, old n=23), (two-tailed unpaired Welch’s-test). **(E–G)** Age comparisons for ATP (E), NAD⁺ (F) and GSH (G), shown separately for females (upper plots) and males (lower plots). Tissues are liver, pancreas, gastrocnemius muscle, spleen, heart, pgWAT, brain and kidney (n=12 per age group and gender) (two-tailed unpaired Welch’s-test).

### **Figure S2.:** **Remodeling of mitochondrial metabolism, instead of mitochondrial dysfunction, underlies tissue aging trajectories**

**(A)** Distributions of log₂ fold changes (aged/young) among curated mitochondria-associated metabolites measured in whole-tissue extracts. Young and old mice were compared separately within each tissue using unpaired Welch’s *t* tests. For each metabolite class or individual metabolite, the eight tissue comparisons were corrected together using the two-stage step-up procedure of Benjamini, Krieger, and Yekutieli at a false discovery rate of 5% (*Q* = 0.05). Each mouse was treated as one biological replicate. Each violin summarizes the metabolite-level changes for one tissue (young n=24, old n=23), (two-tailed unpaired Welch’s-test). **(B)** Within-tissue PCAs of the same metabolite set, shown separately for females and males. Circles denote young mice and squares denote aged mice (n=12, per age group and gender).

### **Figure S3.:** **Mitochondrial Genome Copy Number and Detectable Heteroplasmic Single Nucleotide Variant Burden are Maintained During Aging**

**(A)** Sex-stratified heatmap of log₂ fold changes (aged/young) in relative mtDNA abundance by qPCR for the eight tissues in Figure 3A (n=6, age group and gender). **(B)** Six-class substitution spectrum of qualifying heteroplasmic mtDNA SNVs, stratified by tissue and age group. Each distinct genomic substitution was counted once per tissue and age group, regardless of recurrence across samples. Variants detected in multiple groups were counted in each corresponding group. **(C)** Predicted functional consequences of qualifying heteroplasmic mtDNA SNVs in young and aged mice, grouped as missense, synonymous, mt-rRNA/tRNA, or regulatory variants. Each distinct genomic substitution was counted once per age group, regardless of recurrence across samples or tissues. **(D–K)** Whole-tissue metabolite-ratio comparisons between young and aged mice, shown separately for females (left) and males (right) in liver (D), pancreas (E), gastrocnemius muscle (F), spleen (G), heart (H), pgWAT (I), brain (J) and kidney (K). The panels show NAD⁺/NADH, fumarate/succinate, DHAP/G3P, the orotate–dihydroorotate pair and ATP/ADP. DHAP denotes dihydroxyacetone phosphate, G3P denotes glycerol 3-phosphate, and DHO denotes dihydroorotate (n=12 per age group and gender). Statistical comparisons between young and aged mice were performed using unpaired t-tests for each metabolite ratio, separately for each tissue and sex. Multiple comparisons were corrected across the five metabolite ratios within each tissue and sex using the two-stage step-up procedure of Benjamini, Krieger, and Yekutieli, with a false discovery rate (FDR) of 5%. Asterisks indicate comparisons meeting the FDR threshold (*q* < 0.05). nd, no discovery.

### **Figure S4.:** **The mitochondrial ETC remodels during aging**

**(A, B)** Absolute quinone abundance per ug protein from mitochondrial fractions (A) ubiquinone (UQ), (B) rhodoquinone (RQ) across tissues, ages combined (n=47) **(C–J)** UQ abundance in young and aged females (left) and males (right) in liver (C), pancreas (D), gastrocnemius muscle (E), spleen (F), heart (G), pgWAT (H), brain (I) and kidney (J) (n=12 age group and gender). **(K–N)** Sex-stratified RQ abundance in pancreas (K), pgWAT (L), brain (M) and kidney (N) (n=12 age group and gender). Age-associated differences in protein-normalized UQ and RQ abundance were assessed separately for each tissue and sex using two-tailed unpaired Welch’s *t*-tests.

**Table S1. Qualifying heteroplasmic mitochondrial DNA single-nucleotide variants identified in young and aged mouse tissues.** The *Qualifying SNVs* worksheet lists 15 distinct qualifying SNVs detected across heart, kidney, liver, and gastrocnemius muscle, including genomic position, substitution class, predicted functional consequence, carrier mice, and heteroplasmy range. The *Sample Level Heteroplasmy* worksheet reports 46 qualifying sample-level observations, including tissue, age group, sex, heteroplasmy, sequencing depth, alternate-allele read support, and variant-caller results. Variants were required to have heteroplasmy ≥1% and <95% and pass the quality criteria described in the Methods.
